# Calibration of the human fear system: unmasking individual differences

**DOI:** 10.64898/2026.12.11.773184

**Authors:** Lisa Wirz, Erno J. Hermans, Nils Kohn, Guillén Fernández

## Abstract

Investigating individual differences in defensive system functioning is critical for understanding pathological fear and anxiety. However, unambiguous cue-outcome contingencies of regular fear conditioning may mask such differences, and thus potential links with known vulnerability factors in healthy individuals. To unmask individual differences, we used a fear conditioning paradigm that - after a period of predictable threat and safety - introduces uncertainty by means of a novel cue with no prior learning history, forcing participants to rely on intrinsic expectations. In 578 participants, we examined whether stress-related vulnerability factors are associated with individual differences in uncertainty reactivity (intrinsic threat/safety expectations) and fear system flexibility (updating of expectations), and whether these processes relate to psychological distress. Early-life adversity was associated with greater uncertainty reactivity, indicating a tendency to expect threat under ambiguity. A heightened tendency to negatively appraise (self-reported catastrophizing) and respond to potential threat (cortisol stress reactivity) was associated with reduced fear system flexibility, indicating difficulties resolving uncertainty despite disconfirming evidence. Reduced fear system flexibility was linked to greater occupational exhaustion, particularly among individuals with blunted cortisol responsiveness, consistent with a role of reduced (perceived) safety in burnout. These findings suggest that stress-related developmental, biological, and cognitive vulnerability factors shape distinct aspects of fear system calibration. While early life adversity shapes the appraisal of uncertainty, trait-like differences in threat sensitivity shape the ability to resolve uncertainty. These partially dissociable processes may inform research on intolerance of uncertainty and fear generalization, and represent complementary pathways through which vulnerability to stress-related psychopathology emerges.

## Introduction

The fear system has evolved to optimally predict and respond to threat. While generally adaptive, fear that is disproportionate to the actual threat, generalizes too broadly, or persists after cessation of threat, is maladaptive (Lissek et al., 2010; Krypotos et al., 2015; Rosen and Schulkin, 2022). Pavlovian fear conditioning serves as a primary experimental model for these processes. It entails repeated pairing of a neutral stimulus (conditioned stimulus plus, CSP) with an aversive outcome (unconditioned stimulus, US; e.g., an electrical shock), causing a conditioned response (CR) indicative of fear (e.g., increases in electrodermal activity) that is eventually elicited by the CSP alone. This paradigm has provided critical insights into how fear is acquired and extinguished again through repeated exposure to the CSP without the US. Meta-analyses suggest that patients with anxiety disorders compared to healthy controls exhibit increased fear responses to conditioned safety cues during acquisition (Duits et al., 2015). However, in healthy individuals, efforts to establish consistent links between known vulnerability factors and individual differences in fear processes have proven difficult (Beckers et al., 2013; Beckers et al., 2023). Instead, findings are characterized by inconsistencies and a prevalent number of null findings (for a systematic overview see (Lonsdorf and Merz, 2017). Yet, if dysfunctional processes underlying fear conditioning contribute to the development of anxiety- and trauma-related disorders, known vulnerability factors should also be associated with individual differences in fear processes in healthy individuals, consistent with a dimensional view of psychopathology (Cuthbert, 2014).

The primary reason for these null findings may be that traditional fear conditioning tasks are characterized by predictable cue–outcome contingencies. It therefore represents a "strong situation": a situation that reduces the influence of interindividual differences because it exerts a strong influence on behavior (Lissek et al., 2006). In clinical anxiety, in which patients exhibit a strong bias towards expecting threat, even unambiguous cue-outcome associations reveal differences compared to healthy controls in responding to conditioned safety cues (Duits et al., 2015), whereas no differences were observed in physiological and behavioral responses to conditioned threat cues, besides stronger negative affect ratings (Kausche et al., 2025). In contrast, more subtle sub-clinical biases within a healthy population are likely masked by highly predictable cue-outcome contingencies, which promote convergent responses across individuals. This is not surprising, since exhibiting fear in the face of a cue that is very likely to be followed by an aversive outcome, is an adaptive response, and a robust and reliable phenomenon in experimental research. To reveal differences between healthy individuals with diverse risk profiles, it appears to be necessary to ‘weaken’ the situation by introducing uncertainty. Although one could argue that lowering the reinforcement rate introduces uncertainty, responses are constrained by prior associative learning. In contrast, a novel cue lacks a cue-outcome learning history, requiring individuals to generate expectations in the absence of learned contingencies. We therefore applied a fear conditioning paradigm, in which a period of stable predictable threat (threat cue always followed by shock) and safety (safe cue never followed by shock) was followed by the introduction of a novel cue. The novel cue was unexpected, potentially threatening, and had no prior associative learning history, creating a state of uncertainty (Kagan, 2009), which required individuals to rely on their intrinsic expectations regarding threat or safety. In line with a distinction between fear as being elicited by an immediate and identifiable threat, and anxiety arising in the context of uncertain or potential future threat (Öhman, 2008), responses to the novel cue may more closely capture anxiety and may therefore be more informative. Importantly, adaptive responding depends not only on initial reactions to ambiguity, but also on the ability to flexibly update expectations when new information becomes available (Schiller et al., 2008). Such flexibility has been shown to predict the success of exposure therapy in anxiety (Zbozinek et al., 2026). For this reason, we investigated flexibility of the fear system, the ability to update expectations in light of new information, thereby resolving the novelty-induced uncertainty. In line with a dimensional view of psychopathology (Cuthbert, 2014), unmasking individual differences by means of this paradigm may allow us to investigate the link between known vulnerability factors and intrinsic threat expectations.

Within the framework of a diathesis-stress model, the pathogenesis of clinical anxiety is best understood as a dynamic interaction between vulnerabilities and proximal stressors (Mineka and Oehlberg, 2008). While some vulnerability factors, such as genetic risk, are fixed, stress is a dynamic risk factor that fluctuates over time and represents a modifiable target for prevention and intervention. To capture the complexity of stress dynamics, it is crucial to examine stress at different levels and timescales. Specifically, while early-life adversity establishes a baseline vulnerability, recent life adversity determines the proximal stress load. This historical context (Bunea et al., 2017), as well as habitual cognitive regulation strategies as a means to manage stress (Lewis et al., 2018), may shape an individual’s stress reactivity. If a bias towards expecting threat is a fundamental mechanism underlying the development of clinical anxiety, these distinct markers of stress exposure, regulation, and reactivity should be systematically linked to individual differences in responding to uncertainty.

Despite inconsistent findings in the literature, a few studies point towards associations between fear processes and stress-related vulnerability factors. Both early and recent life adversity have been linked to impaired threat and safety discrimination (Scharfenort et al., 2016; Machlin et al., 2019; Klingelhöfer-Jens et al., 2025; Samaey et al., 2025). Effects of stress reactivity are less clear, but research suggests that the stress hormone cortisol inhibits or enhances fear acquisition in a time- and sex-dependent manner (Merz et al., 2016). Beyond these direct effects, cortisol reactivity was shown to be altered in individuals exposed to early-life adversity (Bunea et al., 2017), as well as in clinical anxiety, depression (Zorn et al., 2017), and burnout (Jönsson et al., 2015). Accordingly, cortisol reactivity may represent an important biological moderator, shaping the association between stress-related vulnerability and fear-related processes. Finally, while maladaptive cognitive regulation styles such as worrying have been associated with an overall increase in fear responses to both the threat and safe cue (Gazendam and Kindt, 2012), positive appraisal and mindfulness appear to reduce conditioned fear responses (Treanor, 2011; Dar and Asthana, 2025). Critically, however, findings remain inconsistent, with substantial heterogeneity regarding both the fear processes involved (acquisition, extinction, or return of fear) and whether effects are driven by enhanced responding to safe cues, attenuated responding to threat cues, or both. Furthermore, impaired threat and safety discrimination alone cannot distinguish between a general associative learning deficit and a specific overestimation of threat. By using a novel cue that is independent of the fear acquisition phase, our paradigm allows us to draw conclusions about the latter, by examining an individual’s priors regarding threat and safety. These priors, which are likely shaped by stress-related vulnerability factors, may more closely reflect anxiety-related processes. Thereby, they may clarify the inconsistent findings with respect to the link between fear conditioning and trait anxiety (Lonsdorf and Merz, 2017), and provide insights into the shared vulnerabilities of depression. Furthermore, burnout represents a compelling exploratory target, as it is hypothesized to be maintained by a lack of (perceived) environmental safety (Almén, 2021). By examining these domains, we can determine whether an individual’s default response to uncertainty serves as a shared marker of vulnerability.

The aim of this study was therefore to investigate whether stress-related vulnerability factors are associated with individual differences in responding to and resolving uncertainty, and whether such differences may serve as markers of vulnerability within clinically relevant domains. To do so, a large population-based sample with sufficient inter-individual variability is needed. The Healthy Brain Study cohort represents such a heterogeneous sample of individuals (Healthy Brain Study consortium et al., 2021), and we analyzed fear-potentiated startle data in 578 individuals who completed a fear conditioning task. In this task, a period of predictable threat and safety was followed by introduction of a novel cue. By measuring both the initial response to the novel cue (uncertainty reactivity) and subsequent adjustments when new evidence indicates safety (fear system flexibility), we assessed what the default expectations are (tendency to expect threat or safety), as well as how they are subsequently updated. We hypothesized that known stress-related vulnerability factors (early and recent life adversity, heightened acute stress reactivity, and maladaptive compared to adaptive stress regulation strategies) would be predictive of stronger uncertainty reactivity and impaired flexibility, which in turn might be associated with increased psychological distress.

## Materials and Methods

### Participants

The Healthy Brain Study (HBS) is a large-scale longitudinal observational study with experimental elements investigating a population-based sample of over 900 healthy individuals (30-39 years of age), who completed a multitude of measures in the laboratory and in their real-world environment. Based on our variables of interest, we selected demographic, questionnaire, salivary cortisol, and task data from 835 participants who completed the fear conditioning paradigm. All participants provided informed, written consent in accordance with experimental procedures approved by the local ethical review board of Radboud University Medical Center (reference number: 2018–4894) and the Declaration of Helsinki (World Medical Association, 2013). A full description of the study design is provided in the HBS protocol paper (Healthy Brain Study consortium et al., 2022).

### Fear conditioning

#### Task

To investigate individual differences in intrinsic expectations of threat and safety, a fear conditioning paradigm, which was an adapted version of previous publications (van Ast et al., 2012; van Ast et al., 2022), was implemented (**Figure 1**).

**Figure 1.**
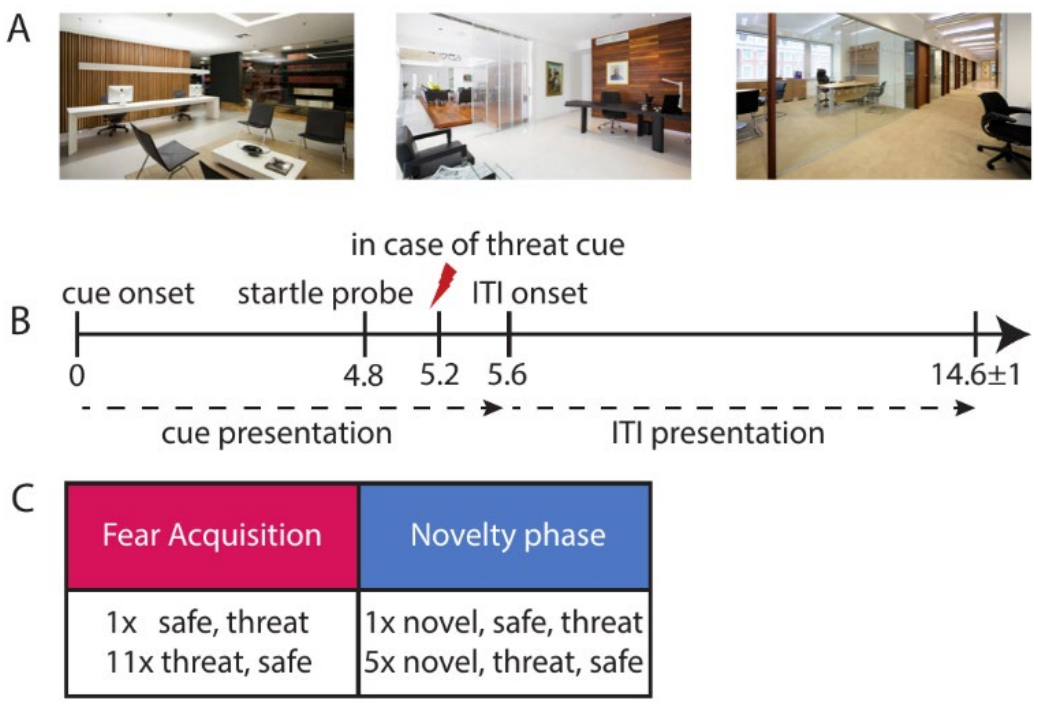
Fear acquisition task design. (A) Three pictures used as threat, safe, and novel cues. (B) During each trial, the cue was shown for 5.6 s, followed by an intertrial interval (ITI) of 9 ± 1 s. A startle probe was administered 4.8 s after cue onset and in case of the threat cue was followed by shock 5.2 s after cue onset. (C) Trial order in the acquisition and novelty phases.

The task started with a probe habituation phase, in which four startle probes were presented separated by an interval of 9, 11, or 13 s in order to reduce initial reactivity of blink responses. This was followed by a cue habituation phase, in which each cue (in total three pictures of different office environments) was shown twice for 8 s with a startle probe given 3, 4, or 5 s after cue onset to familiarize participants with the cues (one of the cues was only shown once due to a coding error).

In the acquisition phase, participants were repeatedly presented with the cues (a picture of a male in a suit was superimposed on the office picture after 0.8s; since this was done for all office pictures and it therefore has no predictive value, we will ignore this unimportant detail for the remainder of this manuscript). During each trial, the cue was presented for a duration of 5.6 s, followed by an inter-trial interval of 9 ± 1 s. In the acquisition phase, the threat cue was always followed by an electrical shock (MAXTENS 2000, Bio-Protech), which was given through two Ag/AgCl electrodes attached to the middle and ring fingers of the left hand, whereas the safe cue was never paired with shock. Shocks in threat cue trials were given 5.2 s after stimulus onset. The individual intensity of the electrical shocks for the fear acquisition training was previously determined by means of an ascending staircase procedure, with a final intensity that should have felt unpleasant but not painful (intensity varied in 10 steps between 0 and 80 mA). In total, 12 trials per condition were presented (fixed trial order: 1x safe cue and threat cue followed by 11x threat cue and safe cue).

In the novelty phase (no break in between the two phases), a novel cue was introduced, which was also not paired with shock and six trials per condition were presented (fixed trial order: 1x novel cue, safe cue, threat cue, followed by 5x novel cue, threat cue, safe cue). Which picture served as threat, safe, and novel cues was counterbalanced (N = 196: office 1 = threat cue, office 2 = safe cue; N = 190: office 2 = threat cue, office 3 = safe cue; N = 190: office 3 = threat cue, office 1 = safe cue; N = 2 no information available). The total task duration was approximately 10 min. Before the task, participants were instructed that the goal is to predict when the electrical stimulation (the term shock was not used) would take place and that there would always be a situation in which they would never receive electrical stimulation.

#### Startle responses

Previous research has shown that fear potentiates startle responses (Grillon and Baas, 2003), providing an index for defensive responding to threat (Hyde et al., 2019). Therefore, throughout the task, electromyography (EMG) of the left orbicularis oculi muscle was recorded by means of two Ag/AgCl electrodes attached approximately 1cm below the left pupil and lateral canthus. A reference electrode was placed on the left mastoid. Data were recorded using the BrainAmp ExG device and BrainVision Recorder software (BrainProducts) at a sampling rate of 500 Hz. During each trial, startle reflexes were probed by means of 50 ms bursts of white noise at approximately 105 dB that were provided 4.8 s after cue onset (400 ms before a potential shock).

EMG data were preprocessed using Brain Vision Analyzer (v2.3, BrainProducts). Specifically, a high-pass filter (low cutoff at 28 Hz, 24 dB/oct), a low-pass filter (high cutoff at 250 Hz, 24 dB/oct), and a 50 Hz notch filter were applied in line with published recommendations (Blumenthal et al., 2005). In order to remove harmonic noise in the signal, a band rejection filter at 100 Hz (bandwidth 2, order 4) was used. The signal was then rectified and smoothed (low-pass filter at 14 Hz, 24 dB/oct). Following segmentation (−50 ms to 200 ms after startle probe onset), baseline correction (−30 ms to 20 ms after startle probe onset) was performed. Within each trial, the peak amplitude within a time window of 25-150 ms after startle probe onset was extracted.

A script implemented in Matlab (version R2023b, MathWorks) was then used to detect and remove any trials suffering from artifacts (Klumpers et al., 2010). Specifically, trials were removed if the peak amplitude was detected earlier (before 25 ms) or later (after 115 ms) than what is to be expected. Additionally, trials with excessive baseline activity (> 2 *SD* the mean baseline activity) were removed. Null responses were defined as trials, in which the standard deviation of the signal increased by less than 55% from the baseline (Klumpers et al., 2010). Lastly, for each participant, the peak amplitude data were z-transformed and converted to T-scores, and outlying trials (> 5 * *MAD*) were removed (outliers_mad function from the Routliers package, version 0.0.0.3; (Delacre and Klein, 2019).

#### Participant exclusion

For our startle analyses, we excluded participants with less than three valid trials per condition in any of the two task phases, leading to an exclusion of 70 (8% of 835) participants. In addition, 187 participants (24% of 765), who failed to successfully differentiate between the threat and the safe cue during the acquisition phase (threat cue ≤ safe cue responses averaged over trials 7-12 of the acquisition phase), were excluded. This criterion is essential because a prerequisite for the novel cue to generate uncertainty is the successful learning of prior contingencies. Furthermore, failing to learn at a reinforcement rate of 100% more likely reflects lack of attention or poor startle data quality rather than a learning deficit. The final sample therefore comprised 578 participants (male N = 215, female N = 363; age *M* = 34, *SD*=3). For our indices of interest, additional participants were excluded from these specific analyses due to missing data on specific trials as detailed below.

#### Fear indices

In order to capture individual differences in uncertainty reactivity (initial response to uncertainty reflecting intrinsic threat expectations) and fear system flexibility (updating efficiency when safety is learned), two indices were derived from the startle response data. Uncertainty reactivity was operationalized as the initial response to the novel cue relative to the magnitude of the acquired conditioned response (novel trial 1 – acquisition magnitude [average of differential responses in trials 7-12]). Due to missing data of the first novel cue trial, 45 participants were excluded from this analysis (total N = 533). Fear system flexibility was defined as the differential rate of change between novel and threat cue responses, reflecting how quickly an individual learned to distinguish the novel cue from the known threat. For this purpose, subject-specific slopes were estimated using linear mixed-effects models (lmer function from the lme4 [version 1.1-35.5; Bates et al., 2015] and the lmerTest packages [version 3.1-3; Kuznetsova et al., 2017]), including fixed effects for trial, cue (threat, novel) and their interaction, alongside random intercepts and random slopes for trial per subject. Because these slope coefficients were strongly correlated with initial response magnitudes (novel cue r = -.74, threat cue r = -.58), we calculated a residualized score. Specifically, the differential slopes (threat – novel) were regressed onto the initial differential responses (threat – novel at trial 1) and the residuals were extracted (for the regression lines and distributions of participants around those lines separately for each cue see **Supplementary Figure 1**). The reverse (positive values indicate better fear system flexibility) of this adjusted metric represents fear system flexibility independent of the participant’s initial discrimination magnitude. Due to missing data, 92 participants were excluded from this analysis (N = 47 missing threat trial 1, N = 36 missing novel trial 1, N = 9 missing both first trial; total N = 486). To assess whether predictable cue-outcome contingencies may indeed mask individual differences and thereby also associations with known vulnerability factors, we investigated whether the same predictors and mental health outcomes of interest were associated with differences in fear acquisition strength and learning efficiency (for details see **Supplementary methods**). Since we observed that novelty-induced uncertainty generalized to the safe cue (see **Figure 2A**), we performed the same calculations for the safe cue (for details see **Supplementary methods**).

**Figure 2.**
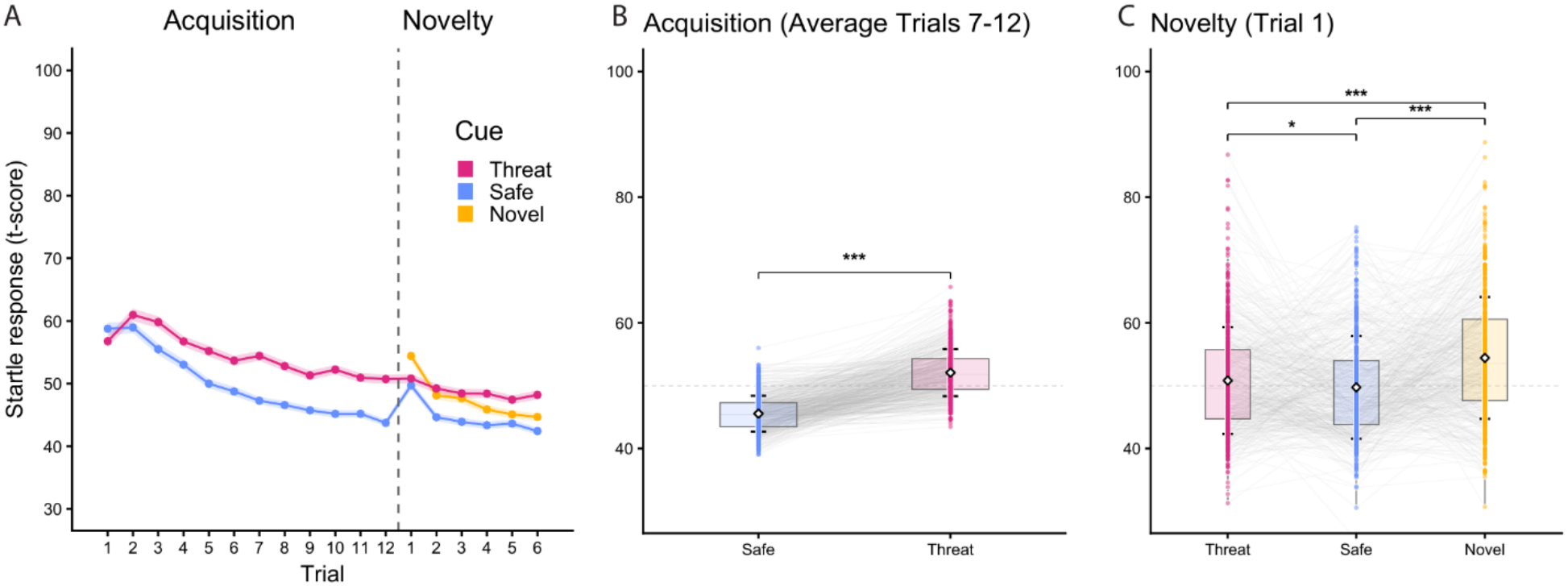
Startle response data from the Acquisition and Novelty phases. (A) Trial-by trial startle responses of the Acquisition (trials 1-12) and Novelty (trials 1-6) phases and (B) averages of late Acquisition (trials 7-12) confirm successful fear acquisition (threat > safe). (C) Startle responses to the first trial of the Novelty phase show that this pattern is interrupted by the occurrence of the novel cue, leading to a large response to the novel cue (novel > threat & safe), and an increase in responding to the safe cue (threat = safe). Shaded ribbons in panel A represent 95% CI. In panels B and C, white diamonds indicate group means and error bars represent standard deviations. * = p < .05, *** = p < .001

### Stress exposure, reactivity and regulation

To investigate markers of stress exposure, reactivity, and regulation as predictors of individual differences in uncertainty reactivity and flexibility, we made use of several questionnaires, as well as cortisol data from an acute laboratory stress induction procedure. Details about the questionnaires and the stress induction beyond the description below can be found on the Healthy Brain Study OSF repository (https://osf.io/jzwrg/). An overview of all predictors and mental health outcomes of interest can be found in **Supplementary Table 1**.

#### Stress exposure

##### Early-life adversity

Early-life adversity was operationalized using two complementary questionnaires. The Childhood Trauma Questionnaire (CTQ; Hagborg et al., 2022) was used to assess severe maltreatment during childhood and adolescence (“When I was growing up…”). For 25 items describing abuse and neglect, participants indicated how often these events happened (1 = never true, 2 = seldom true, 3 = sometimes true, 4 = often true, 5 = very often true; total score range: 25-125). Since we had no subscale-specific hypotheses, the total sum score across all 25 items was used as an index of early-life adversity. The List of Threatening Experiences Questionnaire (LTE-Q; Brugha and Cragg, 1990) assesses the impact of 20 specific life events on a scale from 0 (very little) to 10 (very much; total score range: 0-200). For each event, participants indicated when it had occurred (never, in the past year, > 16 years of age until 1 year ago, < 16 years of age), allowing us to calculate sum scores specifically for childhood and early adolescence. While the CTQ focuses on the frequency of experienced abuse and neglect, the LTE-Q captures the impact rather than the frequency of a broader range of adverse life experiences, and was therefore treated as a distinct index of early-life adversity.

##### Recent-life adversity

To determine the proximal stressor load, we assessed three dimensions of recent-life adversity via self-report. Life events within the past year were quantified using the LTE-Q sum scores for that specific period. Frequency of daily life stressors experienced within the last month were assessed by means of the Hassles and Uplifts Scale (Kanner et al., 1981), of which we calculated the sum score for the 117 (+1 optional) hassles weighted by the stressors’ perceived severity (0 = not, 1 = somewhat, 2 = moderate, 3 = extremely severe). Subjective stress within the last month was assessed by means of the Perceived Stress Scale (PSS; van Eck et al., 1996; Korten et al., 2017). This 10-item questionnaire focuses on the participants’ feelings and thoughts instead of specifying certain stressful events. Given the established relationship between helplessness and anticipatory fear in psychopathology (Salcioglu et al., 2017), we analyzed both the PSS total sum score and the perceived helplessness subscale score.

#### Stress reactivity

##### Laboratory stress induction

For the stress induction, a procedure that took place independently of the fear task, participants were informed that several measures would be taken and that during those measures, a video recording would be made of their facial expressions. They were then asked to indicate how much pain they felt and how stressed they were at this moment on two visual analogue scales displaying 6 smiley faces (the score range was 0-100), while heart rate was measured and a saliva sample to assess cortisol levels was taken. Then the participant’s electrical pain threshold was assessed twice (not reported here), followed by a 5min rest period during which the participants laid down on a stretcher. For the actual stress induction, a modified version of the SECPT (Schwabe et al., 2008) was used, in which participants were asked to immerse their dominant hand into ice cold water (≤ 4°C) for a duration of three minutes while carotid artery diameter changes by means of ultrasound were recorded (not reported here). Immediately after, an electrical pain threshold assessment, another subjective pain and stress assessment, as well as heart rate measure and saliva sample followed. Approximately 20 min after the stress procedure, a third saliva sample was taken. In addition to these samples, participants provided two saliva samples from home, two and one day before the lab visit.

##### Data exclusion

Cortisol sampling time information was removed in case of impossible time stamps that could not be inferred from the other samples with certainty (sampling time information of sample 1 removed from 3 participants). In addition, cortisol sample data were removed if any of the following applied: home sample taken on a different day, much later at night, or much earlier in the morning than intended, or food/beverage intake too close to the sample. In two cases, two values for the same home sample were available possibly due to duplicate saliva analyses, which we averaged. In addition, samples 2 and 3 of one participant who did not do the SECPT according to protocol (water only touched inside of the palm), and two participants who did not complete the SECPT, were excluded.

##### Stress indices

Salivary cortisol concentrations (nmol/l) were transformed using optimal power coefficients to maximize normality and homoscedasticity (*X*^′^ = (*X^λ^* − 1)/*λ* with λ = 0.15 for baseline samples and λ = 0.26 for lab samples), as recommend by Miller et al. (2013)). Cortisol levels of the first lab sample were already slightly elevated compared to the home samples (*t*(543) = −6.82, *p* < .001, 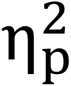 = .01), likely due to the slightly stressful procedures in the lab (e.g. blood drawing). Therefore, baseline cortisol levels were defined as the average of the two home samples or the value of one home sample in case of missing data (N = 557, missing/excluded data N = 21). In order to quantify the cortisol stress response, we calculated the peak increase by subtracting baseline values of the first lab sample (t = −15min with respect to SECPT onset) from post-stressor peak values (t = +35min with respect to SECPT onset; N = 551, missing/excluded data N = 27). We also calculated the area under the curve with respect to ground (AUC_g_; N = 549, missing/excluded data N = 29), which not only takes into account the change over time, but also the level at which these changes occur (Pruessner et al., 2003). Thereby, we can differentiate between stress reactivity (magnitude of increase) and total cortisol volume (AUC_g_). Outliers within those indices were inspected using the Median Absolute Deviation (MAD) method (outliers_mad function of Routliers package; version 0.0.0.3) with a threshold of 5 (Leys et al., 2013) and subsequently removed (3 outliers for baseline and increase, 2 outliers for AUC_g_). The power transformation was evaluated by comparing the distributional properties of the raw and transformed indices (describe function from psych package; version 2.4.12), which confirmed its effectiveness (see **Supplementary Table *2***).

The majority of participants (N = 421) performed the stress procedure after the fear conditioning task. However, 132 participants performed the stress procedure before the fear conditioning task (no information available for 25 participants), with on average 64 min time between onset of the stress procedure and the fear task. The fact that peak cortisol levels (sample 3) were detected on average 15 min before the fear task suggests that cortisol levels for these participants were very likely still elevated for the duration of the task, potentially causing non-genomic effects of cortisol on fear processes (**Supplementary Figure 2**). Therefore, we can investigate whether acutely increased cortisol levels or more trait-like individual differences in cortisol reactivity, independent of acute cortisol levels, might play a role in fear processes.

#### Stress regulation

To assess the participants’ habitual means to regulate their stress levels, we investigated two complimentary questionnaires. (a) The Five Facet Mindfulness (FFM; Bohlmeijer et al., 2011) questionnaire, in addition to the sum score, assesses different facets of mindfulness. Since we had no facet-specific hypotheses, we investigated the sum score of the 24 items. (b) The 36 items of the cognitive emotion regulation questionnaire (CERQ; Garnefski and Kraaij, 2007) assess the habitual use of different cognitive strategies to regulate ones emotions. We focused on two contrasting strategies: positive reappraisal, an established predictor of stress resilience (Riepenhausen et al., 2022), and catastrophizing, a maladaptive strategy and known vulnerability factor (Gellatly and Beck, 2016), which might be particularly relevant when dealing with uncertainty.

### Psychological distress

To investigate whether individual differences in uncertainty reactivity and flexibility may serve as markers of vulnerability within clinically relevant domains, we investigated available self-report questionnaires in the domains of anxiety, depression, and burnout. Specifically, the 16-item Anxiety Sensitivity Inventory (ASI; Reiss et al., 1986; Rodriguez et al., 2004) was used to assess the fear of anxiety-related physiological sensations, and the 16-item Quick Inventory of Depressive Symptomatology Self-Report (QIDS-SR; Rush et al., 2003) to assess sub-clinical symptoms of depression. The Utrecht Burnout Scale A (UBOS-A; Roelofs et al., 2005) was used to investigate the subscale measuring work-related emotional exhaustion, which has been considered the essence of burnout.

### Identification of relevant covariates

For each outcome variable of interest, we ran individual linear regression models with each potential confounding covariate. Potential covariates included sex, age, education, income, alcohol use, smoking, and neuroticism. Covariates with *p* < .2 in this initial screening procedure were included in the final models for that specific outcome.

For cortisol, we performed additional checks. As it is well established that smoking can dampen HPA axis reactivity (Rohleder and Kirschbaum, 2006), we investigated cortisol baseline and stress-induced differences between smokers and non-smokers. We confirmed that only non-smokers, but not smokers, showed a stress-induced cortisol increase (difference from 0 in non-smokers: *t*(431) = 3.41, *p* < .001, 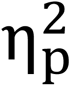 = .03; non-smokers > smokers: *t*(181) = 3.03, *p* = .003, 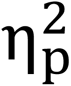 = .05). If menstrual cycle phase in females is not controlled for, HPA axis reactivity has been shown to differ between males and females (Kirschbaum et al., 1992), which we confirmed in our sample by showing that only in males was there a stress-induced cortisol increase (difference from 0 in males *t*(201) = 2.17, *p* = .030, 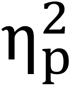 = .02), whereas this was not the case in females (difference from 0 in females *t*(340) = 1.15, *p* = .250, 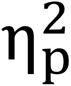 = .003). For these reasons, we included smoking and sex as relevant covariates in the models investigating cortisol as a potential predictor of fear processes. An overview of the covariates that were included for each of the outcome measure can be found in **Supplementary Table 3**.

### Statistical analyses

Statistical analyses were performed in R (version 4.4.1; R Core Team, 2024). Continuous predictors were mean-centered before being added to the models in order to reduce non-essential collinearity. Directed hypotheses were investigated separately using linear regression models (lm function from base stats package in R), including the covariates that met a pre-specified criterion of *p* < .2 in likelihood ratio tests. Specifically, to investigate stress exposure, reactivity and regulation, each index (**Supplementary Table 1**) was investigated as a separate predictor of uncertainty reactivity and fear system flexibility. In the models examining cortisol stress reactivity, stress order (before vs. after the fear task) was included as between-subject factor, as the association between cortisol reactivity and uncertainty reactivity and fear system flexibility may depend on whether cortisol levels were acutely elevated during the fear task (stress before: N = 132), or not, in which case more trait-like individual differences in cortisol reactivity may play a role (stress after: N = 421; N=25 no information available). If any of the predictors of interest showed not only a significant association with indices of the novelty phase, but also with fear acquisition (see **Supplementary methods**), hierarchical linear regression models were compared using nested F-tests and changes in explained variance (Δ*R*²). Furthermore, to directly test whether the strength of the association differed, dependent overlapping correlation coefficients were compared using the cocor package (Version 1.1-4; Diedenhofen and Musch, 2015).

We then explored the potential moderating role of cortisol reactivity. Based on the univariate analysis results, we explored two models: (1) To investigate whether cortisol stress reactivity moderated the association between early-life adversity and uncertainty reactivity, a linear regression model that included the predictor, moderator, and their interaction term was assessed (in addition to the established covariates: sex and smoking). (2) To investigate the role of cortisol stress reactivity in the association between catastrophizing tendency, fear system flexibility, and occupational exhaustion, a moderated mediation model was estimated using structural equation modeling (SEM; sem function from the lavaan package; version 0.6-19; Rosseel, 2012). The model tested whether cortisol reactivity moderated the association between catastrophizing tendency and fear system flexibility, or between fear system flexibility and occupational exhaustion. Direct effects of catastrophizing tendency and cortisol reactivity on occupational exhaustion were included to account for associations not operating through fear system flexibility. Moderation effects were evaluated by including interaction terms between the predictor and moderator variables. The indirect association between catastrophizing tendency and occupational exhaustion through fear system flexibility was estimated as the product of the constituent path coefficients. Parameters were estimated using maximum likelihood estimation and significance of indirect effects was evaluated using bias-corrected bootstrap confidence intervals based on 5,000 bootstrap resamples. To probe significant moderation effects, simple slopes analyses were conducted by evaluating the conditional effect of the predictor on the outcome at low (−1 *SD*), average (*M*), and high (+1 *SD*) levels of the moderator. In addition, the exact regions of significance across the continuous range of the moderator, where the association between the predictor and outcome was statistically significant, were identified (Curran et al., 2006). Simple slopes and Johnson–Neyman intervals were computed using the interactions package (version 1.2.0; Long, 2024).

For all models we checked for multicollinearity (vif function from the car package; version 3.1-2; Fox and Weisberg, 2019) and accepted variance inflation factors (VIF) < 2. Missing data were handled using listwise deletion, statistical significance was set at *p* < .05 and all post-hoc t-tests were two-tailed and Bonferroni corrected for multiple comparisons. To facilitate comparison across models, we calculated standardized regression coefficients (β) using the effectsize package (version 0.8.9; Ben-Shachar et al., 2020). We also report 95% confidence intervals (CI) and partial eta squared 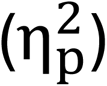 as effect size estimates for regression coefficients. Overall model fit of the linear regression models was evaluated using omnibus F-tests and adjusted *R*². For the SEM analysis, model fit was evaluated using the χ² test statistic, comparative fit index (CFI), Tucker-Lewis index (TLI), root mean square error of approximation (RMSEA), and standardized root mean square residual (SRMR). **Supplementary results** report main effects of the fear task, results regarding the safe cue (similar to how uncertainty reactivity and fear system flexibility were calculated), as well as associations of our predictors of interest with fear acquisition strength and efficiency.

For additional sample information, descriptives and Cronbach’s alpha for internal consistency (psych package; version 2.4.12; Revelle, 2024) – where appropriate – are reported in **Supplementary Table 4**. Zero-order correlations (Pearson’s correlation coefficients) between all predictors and mental health outcomes of interest are depicted in **Supplementary Figure 5**.

### Deviations from the preregistration

This study was registered on OSF (https://osf.io/gf4v2/), but preregistered analyses were not feasible. Due to some information about the fear task only becoming available once we had received and started the analysis of the data, the project is conceptually different. Description of the background, calculation of some of the indices and the choice of some of the predictors have significantly changed. Specifically, since this task turned out not to be suitable to investigate fear generalization, but rather responding to uncertainty, we did not calculate the preregistered generalization indices. We also decided to drop the physiological health predictors as they were the least relevant, and focused on the most likely stress-related predictors instead. Therefore, even though the preregistration was made with the best intentions, it is only partially representative of this manuscript. The main goal, however, remained the same.

## Results

### Individual differences in intrinsic threat expectations

Group-level analyses confirmed successful fear acquisition (**Figure 2A-B**) and initial reactivity to the novel cue (see **Supplementary results** for full statistical details). **Figure 2C** illustrates individual variation in response to novelty-induced uncertainty, providing a basis for investigating how these individual differences relate to stress-related vulnerability factors and psychological distress.

### Stress exposure, reactivity, and regulation predict fear system responses

#### Stress exposure: early-life adversity predicts enhanced uncertainty reactivity

To assess the role of stress exposure, we investigate early and recent life adversity as potential predictors of uncertainty reactivity and fear system flexibility. The overall model, including early-life adversity as a predictor of interest for individual differences in uncertainty reactivity was significant (*F*(2, 458) = 6.23, *p* = .002), explaining 2.2% of the variance (Adj. *R²* = .022). Importantly, early-life adversity during childhood and early adolescence (LTE-Q) was a significant positive predictor (β = 0.11, 95% CI = [0.02, 0.21], *p* = .014, 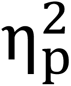 = .01), suggesting that individuals with a higher number of impactful life events before the age of 16 exhibited stronger startle responses when encountering the novel cue for the first time, which is indicative of a stronger tendency to expect threat under uncertainty (**Figure 3**). To ensure this result was not driven by the positive skew of the early-life adversity measure, we compared individuals with no reported early-life events to those with one or more impactful events. This binary model remained significant (*t*(458) = 2.52, *p* = .012), confirming that the association reflects a robust difference in uncertainty reactivity between individuals with and without a history of impactful early-life events. Early-life adversity in terms of frequency of severe maltreatment during childhood and adolescence (CTQ), however, was not a significant predictor (*p* = .987). Although the two questionnaires were moderately correlated (*r* = .44), the discrepancy may stem from the fact that the CTQ assesses the frequency of maltreatment, whereas the LTE-Q assesses the perceived impact of a broader range of adverse life events. Compared to early-life adversity, indices of recent life adversity (within the past month or year) were no significant predictors (both *p* ≥ .686), although life adversity experienced within the past year predicted lower fear acquisition strength when non-learners were included (*p* = . 014; not significant when excluding non-learners *p* = . 859; no association with early-life adversity; **Supplementary results**). To conclude, whereas impactful, adverse life events experienced during childhood and early adolescence may program an individual towards higher threat expectations under uncertainty, recent life adversity showed no influence.

**Figure 3.**
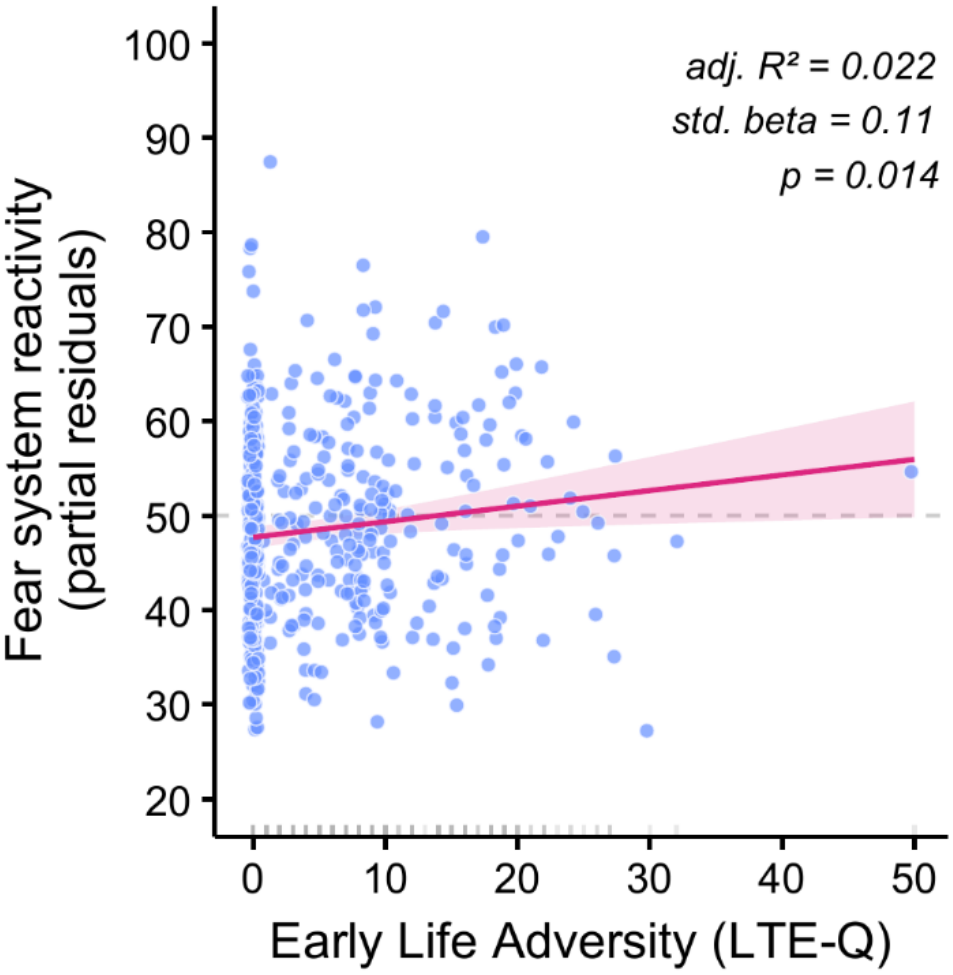
Impact of early-life adversity on uncertainty reactivity. Perceived impact of adverse events experienced during childhood and early adolescence (< age 16) significantly predicted startle responses to the novel cue (uncertainty reactivity). Scatterplot displays partial residuals adjusted for covariates. Blue dots represent individual participants (jittered); the pink line and ribbon indicate the regression fit and 95% confidence interval. Fear system reactivity is expressed as a residualized T-score centered at 50.

Regarding fear system flexibility, the rate at which threat expectations were updated, no significant associations were found for either early (both *p* ≥ .353), or recent life adversity (all *p* ≥ .263). Notably, early-life adversity (LTE-Q) showed a marginal positive association with the safe compared to the threat slope (β = 0.09, 95% CI = [-0.005, 0.19], *p* = .062, 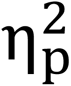 = .01; overall model: *F*(3, 416) = 2.83, *p* = .038), Adj. *R*² = .013), suggesting that individuals who experienced a higher number of adverse early-life events might show a tendency to be more efficient in re-learning to differentiate known safety from threat (see **Supplementary results** for details).

### Stress reactivity: cortisol reactivity predicts reduced fear system flexibility

We then investigated whether our cortisol measures (baseline, reactivity, total volume) predicted uncertainty reactivity or fear system flexibility. None of these predictors of interest were associated with uncertainty reactivity (all *p* ≥ .250). Regarding fear system flexibility, in addition to a significant overall model (*F*(7, 417) = 2.24, *p* = .031), explaining 2% of the variance (Adj. *R*² = .020), stress-induced increases in cortisol, but not baseline or total cortisol volume (all *p* ≥ .280), were associated with a reduced ability to update expectations to the novel compared to the known threat cue (β = −0.14, 95% CI = [-0.26, −0.03], *p* = .016, 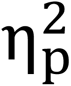 = .01), pointing towards a more rigid response system (**Figure 4**; baseline and total cortisol volume, both *p* ≥ .152). The fact that this effect was independent of stress order (Cortisol increase × Stress order interaction, *p* = .190) suggests that trait-like individual differences in stress reactivity are relevant here rather than acutely increased cortisol levels at the time of learning.

**Figure 4.**
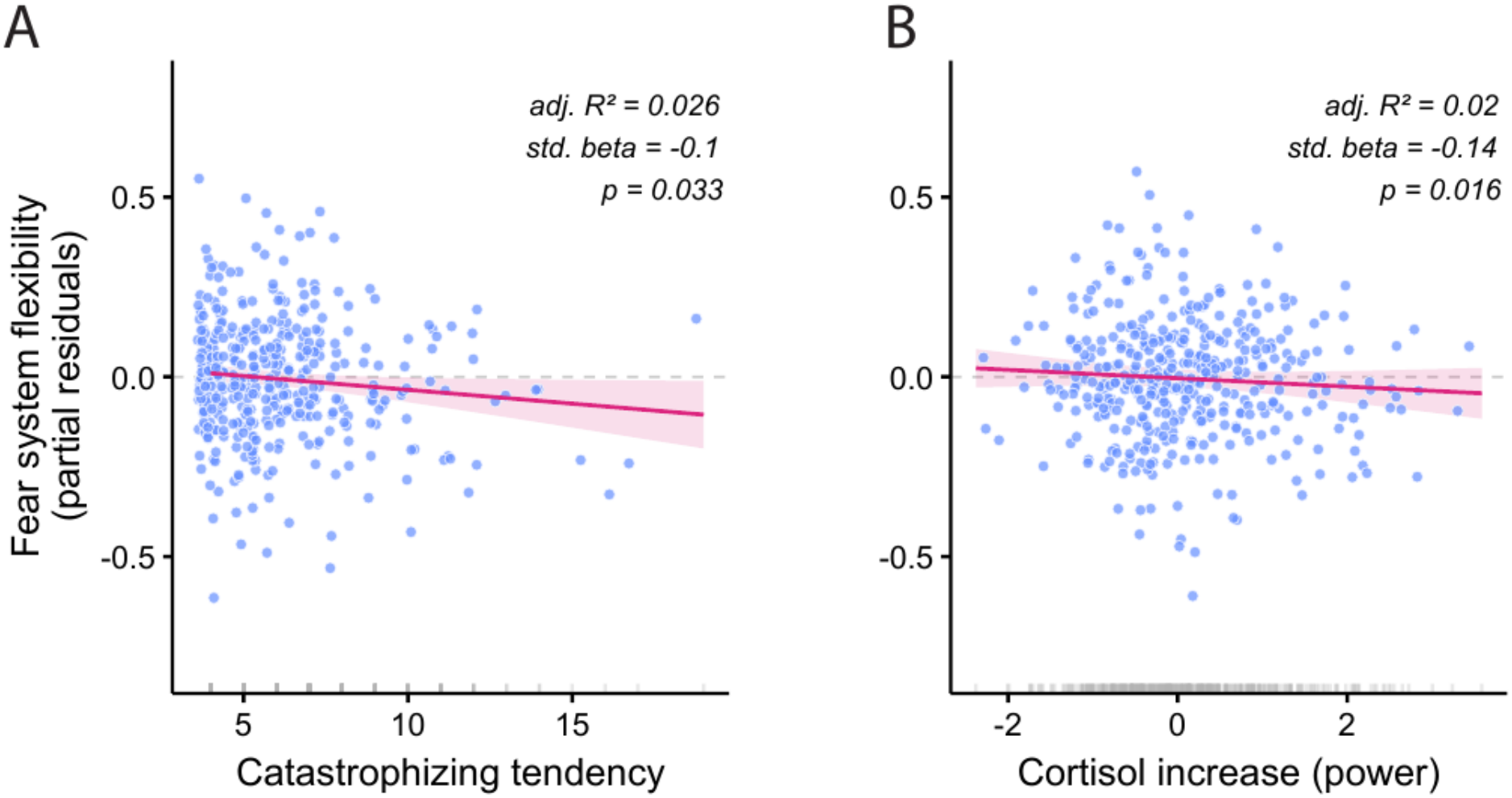
Impact of cortisol reactivity and catastrophizing tendency on fear system flexibility. A stronger cortisol response to an acute stressor, independent of whether cortisol levels were acutely increased during the fear task or not (A), as well as a stronger tendency towards catastrophizing (B), significantly predicted reduced fear system flexibility. Scatterplot displays partial residuals adjusted for covariates. Blue dots represent individual participants (jittered); the pink line and ribbon indicate the regression fit and 95% confidence interval. Fear system flexibility is expressed as a residualized differential slope centered at 0.

### Stress regulation: catastrophizing tendency predicts reduced fear system flexibility

We next investigated whether differences in habitual stress regulation strategies might predict individual differences in uncertainty reactivity and fear system flexibility. With respect to uncertainty reactivity, none of the predictors (FFM – mindfulness, CER – positive appraisal, CER – catastrophizing) showed a significant association (all *p* ≥ .294). While the overall models predicting fear system flexibility, including positive appraisal and catastrophizing tendency as predictors of interest, respectively, were both significant (positive appraisal: *F*(4, 403) = 3.397, *p* = .009, Adj. *R*² = .023; catastrophizing: *F*(4, 403) = 3.507, *p* = .005, Adj. *R*² = .026), only catastrophizing tendency showed a significant negative association (β = −0.10, 95%CI = [-0.20, −0.01], *p* = .033, 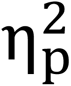 = .01), while positive appraisal showed a marginal positive association (β= 0.09, 95% CI = [-0.01, 0.19], *p* = .075, 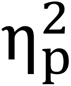 = .01). Thes results suggest that a tendency towards catastrophizing is associated with a reduced ability to update expectations to the novel compared to the known threat cue (**Figure 4B**). In addition, catastrophizing tendency showed a significant negative association with the safe compared to the threat slope (β = −0.14, 95% CI = [-0.24, −0.05], *p* = .004, 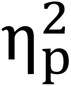 = .02), suggesting that the reduced fear system flexibility extended to the known safe cue (see **Supplementary results** for details).

### Psychological distress: reduced fear system flexibility predicts burnout symptomatology

Lastly, we investigated whether indices of uncertainty reactivity and fear system flexibility were associated with individual differences in psychological distress. Whereas none of our outcomes of interest (anxiety sensitivity, depressive symptomatology, occupational exhaustion) were predicted by individual differences in uncertainty reactivity (all *p* ≥ .582), occupational exhaustion, but not anxiety sensitivity or depressive symptomatology (both *p* ≥ .324), was marginally predicted by individual differences in fear system flexibility (β = −0.09, 95% CI = [-1.29, 0.02], *p* = .056, 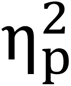 = .01; overall model: *F*(5, 379) = 16.11, *p* < .001, Adj. *R*² = .164). This suggests that a reduced ability to update expectations to the novel compared to the known threat cue was moderately associated with occupational exhaustion (**Figure 5**). Occupational exhaustion was also predicted by individual differences in the ability to re-learn to differentiate the safe cue from the known threat (β = −0.10, 95% CI = [-1.50, −0.01], *p* = .028, 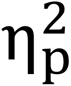 = .01; see **Supplementary results** for details). These results suggest that a generalized deficit in learning to differentiate threat from safety might be a marker for vulnerability to occupational exhaustion.

**Figure 5.**
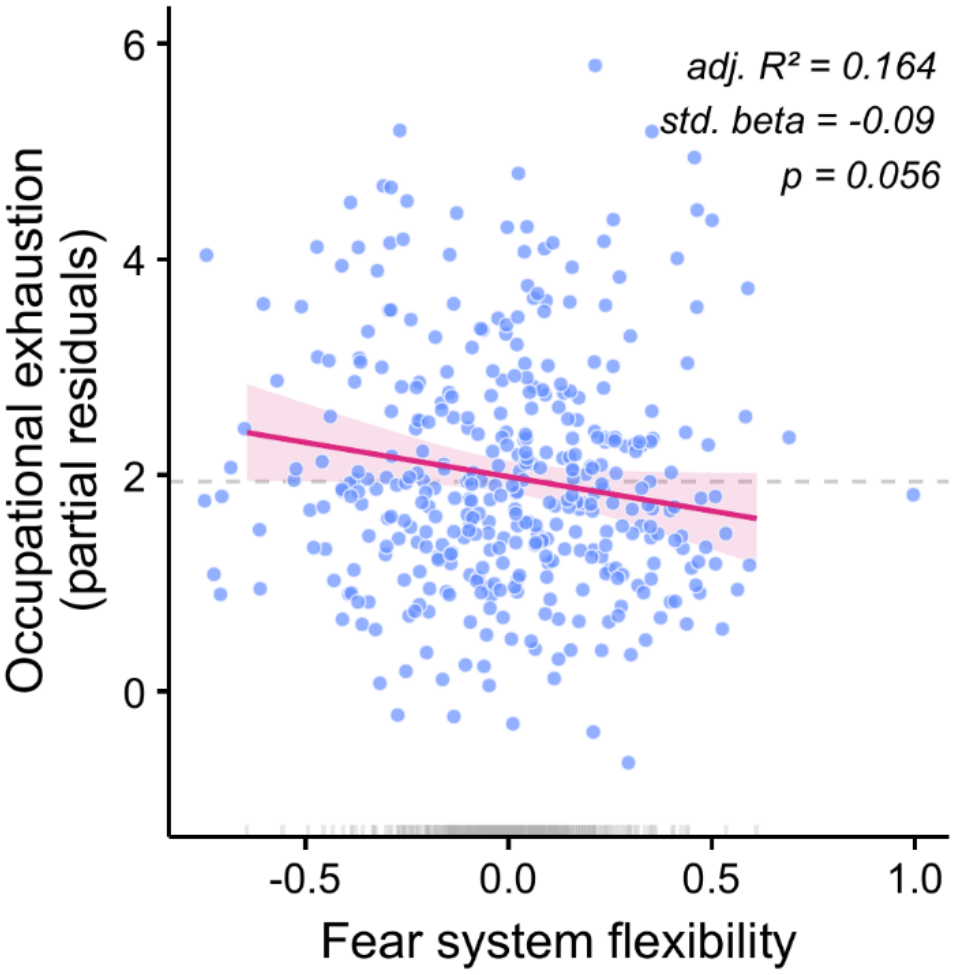
Reduced fear system flexibility predicts occupational exhaustion. A reduced flexibility in updating threat and safety predictions significantly predicted an increase in burnout-related levels of occupational exhaustion. Scatterplot displays partial residuals adjusted for covariates. Blue dots represent individual participants (jittered); the pink line and ribbon indicate the regression fit and 95% confidence interval. Fear system flexibility is expressed as a residualized differential slope centered at 0.

**Figure 6.**
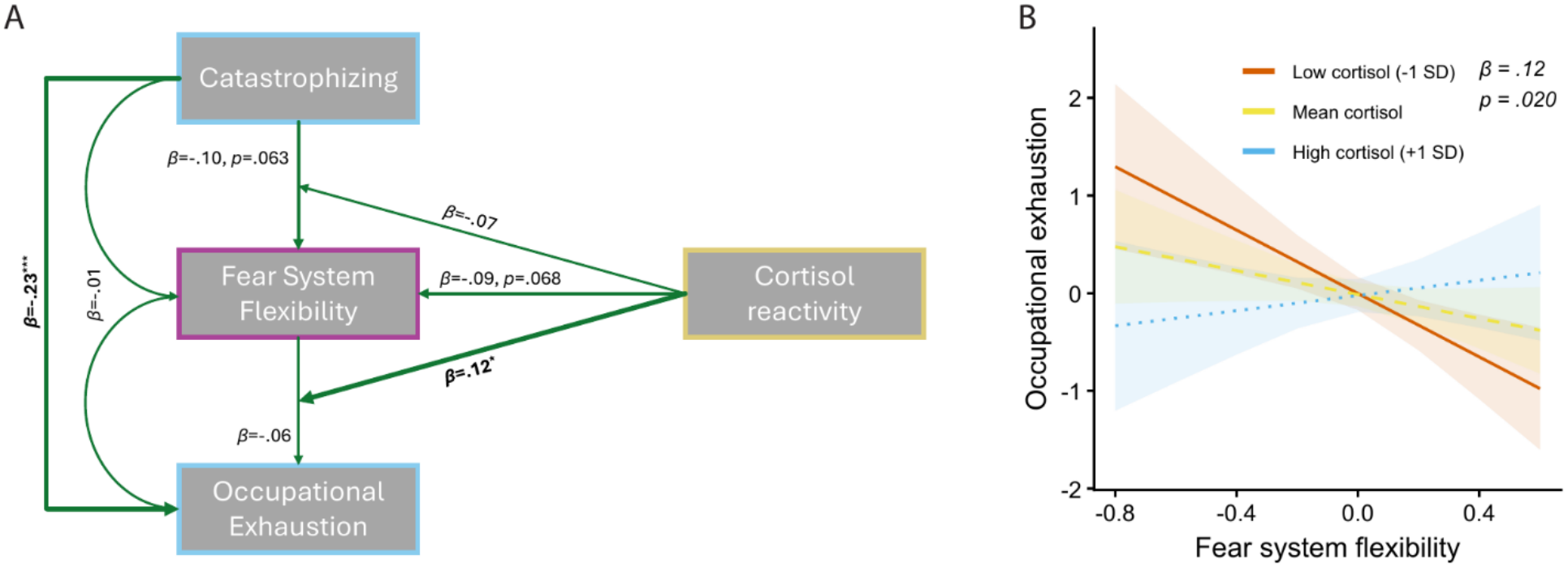
Cortisol reactivity moderates the association between fear system flexibility and occupational exhaustion. (A) Structural equation model showing the relationships among catastrophizing, fear system flexibility, cortisol reactivity, and occupational exhaustion. Standardized path coefficients are displayed. (B) Model-predicted association between fear system flexibility and occupational exhaustion at low (−1 SD), mean, and high (+1 SD) cortisol reactivity. Shaded areas represent 95% confidence intervals. The interaction between fear system flexibility and cortisol reactivity was significant (β = .12, p = .020), indicating that lower fear system flexibility was associated with greater occupational exhaustion among individuals with low cortisol reactivity, whereas this association was attenuated at higher levels of cortisol reactivity.

Interestingly, in contrast to the other predictors of interest (all *p* ≥ .420 when excluding non-learners, all *p* ≥ .105 when including non-learners), also individual differences in fear acquisition performance (magnitude in differential responding over the second half of fear acquisition) were predictive of occupational exhaustion (β = 0.10, 95% CI = [0.01, 0.18], *p* = .025, 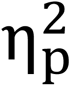 = .02; overall model: *F*(5, 451) = 22.90, *p* < .001, Adj. *R*² = .194), an effect which dropped below significance, however, when including the non-learners (*p* = .062). Specifically, stronger differential fear responses during acquisition predicted stronger occupational exhaustion. Adding fear system flexibility to this model significantly improved model fit (*F*(1, 378) = 5.02, *p* = .026, Δ*R*² = .011), indicating that individual differences in fear system flexibility explained unique variance in occupational exhaustion beyond differences in initial fear acquisition. However, the reverse was also true (*F*(1, 378) = 6.29, *p* = .013, Δ*R*²= .014) and correlations of both predictors with occupational exhaustion did not significantly differ (fear acquisition *r* = .134, fear system flexibility *r* = .105; *z* = −0.38, *p* = .702, 95% CI = [-0.181, 0.122]), suggesting that individual differences in both fear acquisition magnitude and fear system flexibility are independent predictors of occupational exhaustion, each contributing modest unique explanatory variance.

### Cortisol reactivity moderates the association between fear system flexibility and occupational exhaustion

To investigate whether cortisol reactivity may act as a potential biological moderator, we explored two models based on the results above: model 1 investigated whether cortisol reactivity moderated the association between early-life adversity and uncertainty reactivity; model 2 investigated whether cortisol reactivity moderated the association between catastrophizing tendency and fear system flexibility, and/or between fear system flexibility and occupational exhaustion.

Results of model 1 suggest that cortisol reactivity did not interact with early-life adversity to predict uncertainty reactivity, nor did it uniquely contribute to individual differences in uncertainty reactivity (both *p ≥* .296). Even when controlling for individual differences in cortisol reactivity, however, early-life adversity still predicted enhanced uncertainty reactivity (β = 0.12, 95% CI = [0.02, 0.21], *p* = .015, 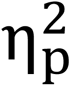 = .01; overall model: *F*(5, 436) = 2.63, *p* = .024, Adj. *R*² = .018). This suggests that early-life adversity was associated with enhanced responding to uncertainty, but that this effect did not depend on individual differences in cortisol reactivity.

The overall fit of model 2 was good (χ²(6) = 6.88, p = .332, CFI = .974, TLI = .939, RMSEA = .019, 90% CI [0.000, 0.071], SRMR = .030), indicating that the model adequately represented the observed data (see **Figure 6A** for relevant paths and statistics). While univariate models suggested that catastrophizing and cortisol reactivity each independently impaired fear system flexibility, these associations both dropped below significance (catastrophizing tendency: β = −0.10, 95% CI = [-0.198, 0.004], *p* = .063; cortisol reactivity: β = −0.09, 95% CI = [-.170, 0.011], *p* = .068). Importantly, the interaction between catastrophizing tendency and cortisol reactivity did not significantly predict fear system flexibility(β = 0.07, 95% CI [-0.027, 0 .177], *p* = .166), providing no evidence that cortisol reactivity moderated the association between catastrophizing tendency and fear system flexibility. In contrast to the simple model, occupational exhaustion was not predicted by fear system flexibility after accounting for cortisol reactivity, catastrophizing tendency, and their interaction terms (β = −0.06, 95% CI = [-0.161,0.044], *p* = .270). However, fear system flexibility showed a significant interaction with cortisol reactivity in predicting occupational exhaustion (β = 0.12, 95% CI = [0.017, 0.217], *p* = .020), suggesting that the association between fear system flexibility and occupational exhaustion varied as a function of cortisol reactivity. The indirect effect of catastrophizing tendency on occupational exhaustion through fear system flexibility, however, was not significant (β = 0.01, 95% CI = [-0.005,0.021], *p* = .380), whereas catastrophizing was directly associated with occupational exhaustion (β = 0.23, 95% CI = [0.140, 0.322], *p* < .001), indicating that a tendency towards catastrophizing was associated with stronger occupational exhaustion.

Simple slopes analyses were performed to follow up on the interaction between fear system flexibility and cortisol reactivity in predicting occupational exhaustion. Results revealed that when cortisol reactivity was low (−1 *SD*, β = 0.52, *p* = .002), but not at average (β = 0.36, *p* = .090) or high levels (+1 *SD*, β = −0.01, *p* = .486), was the negative association between fear system flexibility and occupational exhaustion significant. Johnson-Neyman analyses indicated that the association between fear system flexibility and occupational exhaustion was significant only when cortisol reactivity was below −0.10 units (−0.007 nmol/ml). Although a second region of significance emerged at high cortisol values (> 3.12 units, 3.21 nmol/l), this region occurred at the extreme upper boundary of the observed data range and should therefore be interpreted with caution. Thus, lower fear system flexibility was associated with greater occupational exhaustion among individuals with no cortisol response to the stress procedure, whereas this association was attenuated at higher levels of cortisol reactivity (**Figure 6B**).

Taken together, these findings indicate that cortisol reactivity did not explain or moderate the association between early-life adversity and uncertainty reactivity, but did moderate the association between fear system flexibility and occupational exhaustion. Specifically, reduced fear system flexibility was associated with greater occupational exhaustion only among individuals exhibiting blunted cortisol reactivity.

## Discussion

This study aimed to investigate whether stress-related vulnerability factors, namely stress exposure, reactivity and regulation, are associated with individual differences in intrinsic expectations regarding threat or safety and the updating thereof, and whether such differences may serve as markers of vulnerability within clinically relevant domains. For this purpose, we made use of a fear conditioning paradigm, in which a novel cue was introduced after learning a highly predictable threat-outcome association. Since predictions about the outcome cannot be based on the initial learning episode, a state of uncertainty is created, which reveals individual differences in uncertainty reactivity (intrinsic expectations of threat or safety) and fear system flexibility (updating of initial expectations when new evidence is accumulated).

Individual differences in startle responses to the novel cue could indeed partially be explained by relevant stress-related vulnerability factors. Specifically, exposure to early-life adversity, but not recent stress, was associated with enhanced uncertainty reactivity, suggesting that individuals who experienced a greater number of impactful early-life stressors are more likely to expect threat under conditions of uncertainty. This finding aligns with the proposal that, although early-life adversity encompasses diverse experiences, common to each of these is a deviation from expectations, either through the absence of expected inputs (e.g. neglect) or the presence of unexpected inputs (e.g. abuse; McLaughlin et al., 2014). This history of uncertainty may calibrate threat detection systems toward heightened environmental vigilance, prioritizing the rapid detection of potential danger, an adaptive response in adverse environments. Consistent with this view, individuals with a history of early-life adversity were shown to exhibit an enhanced attentional bias toward threat related cues (Bar-Haim et al., 2007), as well as alterations in associated attentional networks (Mao et al., 2020). We add to this evidence by showing that early-life adversity is associated with a heightened reactivity of the fear system, indicated by enhanced defensive responding to an ambiguous cue. This result is supported by recent neuroimaging results indicating diminished neural differentiation between ambiguous and threat related cues in individuals with greater exposure to early-life adversity (Saragosa-Harris et al., 2025). In contrast to attenuated threat responses previously observed in healthy individuals exposed to early-life adversity (Klingelhöfer-Jens et al., 2025), our findings indicate enhanced defensive responding to a novel ambiguous cue. This suggests that early-life adversity increases the tendency to react defensively, which may more closely align with exaggerated responding to safe cues previously observed in individuals with clinical anxiety (Duits et al., 2015). As such, our paradigm may indeed capture anxiety-related processes. Together, these findings suggest that early adversity may promote a generalized expectation of threat that manifests across cognitive, neural, and physiological levels of processing.

Regarding the ability to flexibly update predictions of threat and safety, our results suggest that both a heightened tendency to negatively appraise (self-reported catastrophizing) and respond to potential threat (cortisol stress reactivity) were associated with diminished fear system flexibility. Consistent with this finding, a study which employed a reversal-learning paradigm, in which threat and safety contingencies switched, demonstrated that acute stress impaired the updating of affective responses following changes in threat predictability, an effect that appeared to result from a failure to appropriately adjust learning rates to the updated reinforcement contingencies (Raio et al., 2017). This finding is further consistent with the broader literature demonstrating that stress promotes a shift from flexible towards more rigid habitual learning systems (Wirz et al., 2018), an effect moderated by mineralocorticoid receptor dependent cortisol actions (Schwabe et al., 2013; Wirz et al., 2017). Here, we extend these findings by demonstrating that beyond the acute effects of cortisol on learning, trait-like individual differences in stress reactivity are likewise associated with a reduced capacity to flexibly update threat and safety expectations. Together, these findings suggest that individuals exhibiting stronger cortisol responses to stress may be more likely to maintain established threat beliefs, even when environmental evidence indicates that these beliefs are not or no longer accurate. Consequently, diminished flexibility in updating threat beliefs may promote a persistent defensive state, even in safe contexts, thereby increasing vulnerability to stress-related psychopathology.

Catastrophizing is a cognitive bias observed across a broad array of psychiatric conditions and per definition an overestimation of threat (Gellatly and Beck, 2016). Our findings effectively link a behavioral measure of this overestimation with a self-report measure of catastrophizing and suggest that individuals with a stronger tendency toward catastrophizing may assign greater weight to threat-related expectations than to disconfirming evidence, resulting in less flexible updating of threat and safety beliefs. A potential neural mechanism underlying this association involves the rostral part of the dorsal anterior cingulate cortex and adjacent dorsomedial prefrontal cortex, crucial brain regions for threat appraisal, whose overly strong engagement has been shown to mediate catastrophizing (Kalisch and Gerlicher, 2014). Heightened recruitment of these regions may bias information processing toward threat-consistent interpretations, diminishing flexible updating of threat and safety predictions. Notably, hyperactivity within these same prefrontal regions has also been implicated in anxiety- and trauma-related disorders (Shin and Liberzon, 2010), suggesting that inflexible updating of threat expectations may represent a shared mechanism linking catastrophizing to psychopathology. Taken together, enhanced stress reactivity and catastrophizing may represent complementary biological and cognitive pathways that converge on a common process characterized by a persistence of threat-related beliefs despite disconfirming evidence, thereby constituting relevant vulnerability factors for stress-related psychopathology.

Lastly, we investigated whether individual differences in uncertainty reactivity and fear system flexibility are able to predict psychological distress in clinically relevant domains. Whereas we expected to find an association within the domain of anxiety, since a tendency to overestimate threat (Abramowitz and Blakey, 2020), as well as perceived unpredictability (Grillon, 2002), have been postulated to be fundamental to anxiety disorders, we did not find such an association. Although a potential reason might be that the questionnaire assessed anxiety sensitivity rather than trait anxiety, which measures the tendency to respond fearfully to anxiety-related symptoms as opposed to a general fearful or anxious response tendency to stress, the two constructs correlate and their distinction is still debated (McWilliams and Cox, 2001). Interestingly, reduced fear system flexibility predicted occupational exhaustion, a core symptom of burnout. This suggests that individuals with greater occupational exhaustion exhibited difficulties flexibly updating threat and safety expectations, which is in line with the observed negative association between psychological safety and burnout (Bitar et al., 2025), and the idea that a lack of (perceived) safety contributes to the maintenance of clinical burnout (Almén, 2021). Although research on burnout is scarce, emotional exhaustion in medical professionals was shown to be associated with reduced gray matter volume in insula and ventromedial prefrontal cortex, crucial regions for threat appraisal and regulation, respectively (Abe et al., 2022). Moreover, a large study in 252 mental health professionals demonstrated that intolerance of uncertainty and psychological inflexibility were among the strongest predictors of burnout symptoms (Malouf et al., 2023). Conceptually, both constructs overlap with fear system flexibility, as they reflect difficulties adapting to ambiguous or changing environmental demands. These findings suggest that individuals who struggle to update threat and safety representations may find ambiguous situations more difficult to navigate and adapt to, which could increase vulnerability to occupational exhaustion. Importantly, the association between fear system flexibility and occupational exhaustion was strongest in individuals with blunted stress system reactivity, which is consistent with research showing that clinical exhaustion is characterized by a blunted cortisol response to stress (Jönsson et al., 2015; but also see Kudielka et al., 2006). However, this association weakened as stress system reactivity increased, suggesting that preserved cortisol responsiveness may mitigate the association between reduced fear system flexibility and occupational exhaustion.

More generally, both uncertainty reactivity and fear system flexibility can be understood through the lens of intolerance of uncertainty. Intolerance of uncertainty refers to a cognitive bias that influences how individuals perceive, interpret, and respond to uncertain situations on a cognitive, emotional, and behavioral level (Dugas et al., 2004). It is suggested to be a transdiagnostic factor across several anxiety and mood disorders (Gentes and Ruscio, 2011; McEvoy and Mahoney, 2012), and may be specifically relevant for disorders associated with impaired fear extinction, such as PTSD (Thibodeau et al., 2015), as it was shown to be associated with impaired extinction learning in healthy individuals (Morriss et al., 2016a). This framework offers a useful account of the processes captured by our task. Specifically, uncertainty reactivity reflects initial responding to uncertainty, whereas fear system flexibility reflects the ability to resolve uncertainty in light of new information. Future research should examine the relationship between established measures of intolerance of uncertainty, such as the Intolerance of Uncertainty Scale (Buhr and Dugas, 2002) and the indices of uncertainty reactivity and fear system flexibility derived from the present paradigm. At the cognitive level, intolerance of uncertainty has been associated with a tendency to interpret ambiguous situations as threatening (Dugas et al., 2004), closely resembling the process indexed by uncertainty reactivity. From this perspective, heightened uncertainty reactivity may reflect a tendency to adopt a "better-safe-than-sorry" strategy when confronted with ambiguity, as is supported by an association with early-life adversity. Catastrophic thinking, in turn, might be a maladaptive emotional response to uncertainty that is reflected in a difficulty to adjust initial responding. Future studies could further extend this framework by examining behavioral responses to uncertainty, for example by incorporating measures of approach and avoidance behavior.

A related concept that our paradigm and associated findings may help elucidate is fear generalization, the tendency to generalize threat expectations to cues that share conceptual or perceptual similarities with a conditioned threat cue. It remains debated whether excessive fear generalization, a core feature of PTSD (Lissek and van Meurs, 2015), stems from imprecise perceptual discrimination, whereby novel cues are perceived as sufficiently similar to the original threat cue to evoke defensive responding, and/or from a maladaptive evaluation of uncertainty, whereby ambiguous cues elicit threat responding despite being recognized as distinct from the threat cue. If the latter is the case, as is suggested by a neuroimaging study which directly tested both hypotheses (Onat and Büchel, 2015), individuals who experience uncertainty as particularly aversive and anxiety-provoking, may be specifically prone to generalize threat to ambiguous cues. Consistent with this interpretation, intolerance of uncertainty has been associated with greater generalization of threat to safety cues, which in turn prolonged threat-safety discrimination during extinction (Morriss et al., 2016b). In this context, the present paradigm may provide a useful experimental approach for investigating how individuals respond to uncertainty and how these responses shape threat generalization. Importantly, the current findings suggest that excessive generalization may arise not only from heightened initial responding to uncertainty (enhanced uncertainty reactivity), but also from difficulties resolving uncertainty once additional information becomes available (reduced fear system flexibility).

In conclusion, the present findings suggest that uncertainty reactivity and fear system flexibility represent two related but potentially dissociable processes of how individuals respond and adapt to uncertainty. By introducing uncertainty through a novel cue, the present paradigm was able to unmask individual differences in these processes that remain largely hidden under highly predictable learning conditions. Whereas early-life adversity was associated with heightened uncertainty reactivity, indicative of a stronger tendency to expect threat under ambiguity, enhanced cortisol reactivity and catastrophizing were associated with reduced fear system flexibility, reflecting diminished capacity to differentiate threat from safety as new information became available. These findings suggest that developmental, biological, and cognitive vulnerability factors may shape how individuals anticipate, interpret, and ultimately resolve uncertainty. As such, this approach may provide a useful framework for investigating mechanisms underlying fear generalization and intolerance of uncertainty, thereby advancing our understanding of stress-related psychopathology.

## Acknowledgements

This research has been conducted using the Healthy Brain Study resource under release number 2024-4. E.J.H is supported by the Dutch Research Council (VI.C.211.106).

## Author contributions

L.W. conceptualized the study, conducted the formal analyses, visualized the data, and wrote the original draft of the manuscript. E.J.H., N.K., and G.F. contributed to conceptualization, and manuscript review and editing. All authors read and approved the final manuscript. G.F. orchestrated the conceptualization of the Healthy Brain Study.

## Data and code availability

For replication purposes, the preprocessed and pseudonymized data as provided by the Healthy Brain Study resource (data transfer agreement 2024-034 under release number 2024-4), can be requested at. Scripts for further preprocessing, data cleaning, figures and analyses, are openly available at https://osf.io/gf4v2/.

## Supplementary methods

### Correlations between first trial responses and slopes

**Supplementary Figure 1.**
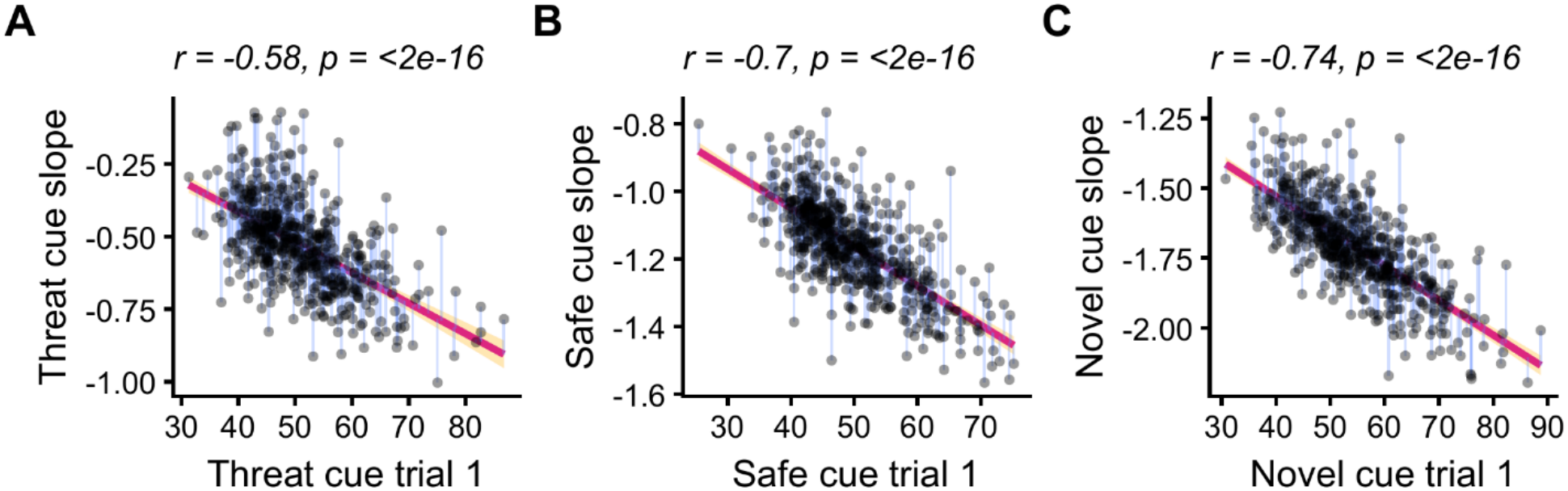
Trial 1 responses regressed onto slopes of the novelty phase, separately for the threat cue (A), safe cue (B), and novel cue (C). Each point represents an individual participant. Vertical blue line segments indicate residual variation around the regression line. Negative correlations were expected because steeper slopes correspond to greater decreases in responding across the novelty phase, which are necessarily constrained by the magnitude of the initial response.

### Calculation of exploratory fear indices

#### Fear Acquisition

We calculated two indices from the acquisition phase startle response data to explore which of our predictors of interest are associated with individual differences in fear learning. The magnitude of the acquired fear (acquisition magnitude) was quantified as the differential (threat – safe cue) startle response averaged over the second half of the acquisition phase (trials 7-12), when the difference between threat and safe cue was stable (**Figure 2A**). In addition, the efficiency of fear acquisition was quantified as the differential rate of change between threat and safe cue responses, reflecting how quickly an individual learned to distinguish between the threat and safe cues. For this purpose, subject-specific slopes were estimated using linear mixed-effects models (lmm function of lme4 package in R), including fixed effects for trial, cue (threat, safe) and their interaction, alongside random intercepts and random slopes for trial per subject. Because these slope coefficients were strongly correlated with initial response magnitudes (threat cue *r* = −.53, safe cue *r* = −.60), we calculated a residualized score. Specifically, the differential slopes (threat – safe) were regressed onto the initial differential responses (threat – safe at trial 1) and the residuals were extracted (for the regression lines and distributions of participants around those lines separately for each cue see **Supplementary Figure 1**). Due to missing data, 62 participants were excluded from this analysis (N = 51 missing threat trial 1, N = 11 missing both first trial; total N = 516).

#### Responding to the safe cue after introduction of the novel cue

On average, responses to the known safe cue (49.8 ± 8.2) increased to the level of the known threat cue (50.9 ± 8.5) as a result of uncertainty introduced by the novel cue. For this reason, we explored the change in differential (threat – safe) responding from acquisition to the initial response after introduction of the novel cue. In addition, as another index of fear system flexibility, we investigated the differential rate of change between safe and threat responses, reflecting how quickly an individual re-learned to distinguish the safe cue from the known threat. Differential residuals were extracted as described in the **Materials and Methods** (**Supplementary Figure 1B**). Due to missing data, 91 participants were excluded from these exploratory analyses (N = 50 missing threat trial 1, N = 35 missing safe trial 1, N = 6 missing both first trials).

### Predictors and mental health outcomes of interest

**Supplementary Table 1.** Table of included predictors and mental health outcomes of interest.

| **Category** | **Instrument** | **Index** |
|---|---|---|
| **STRESS EXPOSURE** |  |  |
| *Early Life Adversity* | Childhood Trauma Questionnaire (CTQ) | Sum score |
|  | List of Threatening Experiences Questionnaire (LTE-Q) | Events experienced <16 years |
| *Current Adversity* | List of Threatening Experiences Questionnaire(LTE-Q) | Events experienced in the past year |
|  | Hassles and Uplifts Scale | Hassles weighted by their severity |
|  | Perceived Stress Scale (PSS) | Sum score<br>Perceived Helplessness subscale |
| **STRESS REACTIVITY** |  |  |
|  | Cortisol | Baseline (at home)<br>Stress-induced: increase & AUCg |
| **STRESS REGULATION** |  |  |
|  | Five Facet Mindfulness (FFM) | Sum score |
|  | Cognitive Emotion Regulation Questionnaire (CERQ) | Positive Reappraisal subscale<br>Catastrophizing subscale |
| **PSYCHOLOGICAL DISTRESS** |  |  |
| *Anxiety* | Anxiety Sensitivity Index (ASI) | Sum score |
| *Depression* | Quick Inventory of Depressive Symptomatology Self-Report (QIDS-SR) | Sum score |
| *Burnout* | Utrecht Burnout Scale A (UBOS-A) | Emotional Exhaustion subscale |

### Cortisol transformation

**Supplementary Table 2.** Changes in cortisol distribution properties after power transformation.

| **Scale** | **Skewness** | **Excess Kurtosis** |
|---|---|---|
| **HOME BASELINE** |  |  |
| Raw (nmol/L) | 7.307 | 79.859 |
| Power-Transformed | 0.077 | 1.335 |
| **ACUTE REACTIVITY (INCREASE)** |  |  |
| Raw (nmol/L) | 2.092 | 8.765 |
| Power-Transformed | 0.762 | 0.733 |
| **AREA UNDER THE CURVE (AUC<sub>G</sub>)** |  |  |
| Raw (nmol/L) | 2.527 | 9.874 |
| Power-Transformed | 0.947 | 1.198 |

*Note: Power transformations followed Miller & Plessow (2013). Baseline λ = 0.15; Reactivity indices λ = 0.26.*

### Cortisol peak with respect to fear task

**Supplementary Figure 2.**
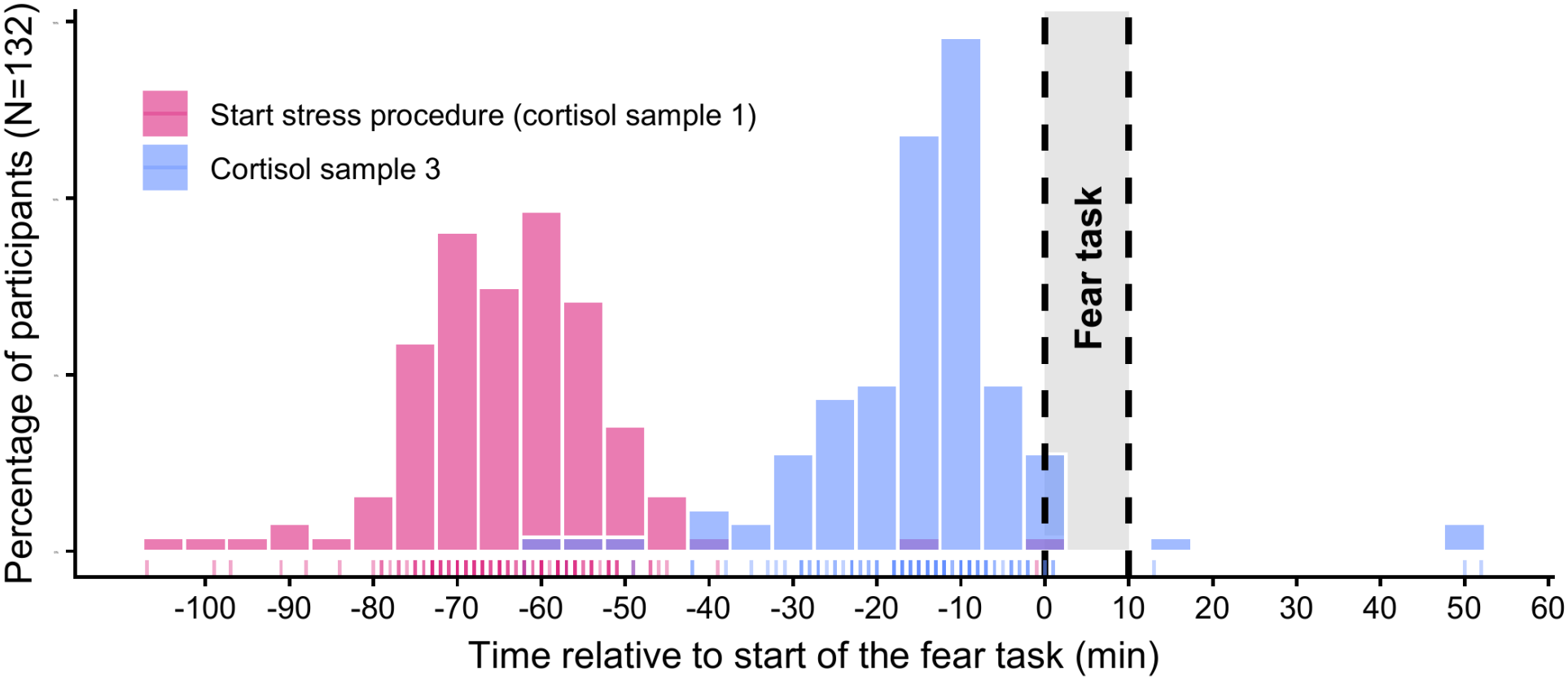
Approximate time of stress procedure (pink) and peak cortisol levels (blue, sample 3) relative to the start of the fear task for participants who performed the stress procedure before the task (N = 132). For the majority of participants, the peak cortisol sample was taken shortly before the task, suggesting that cortisol levels were still elevated during the task.

### Included covariates

**Supplementary Table 3.** Covariates included in the models depending on the outcome of interest.

| **Outcome** | **Age** | **Alcohol Use** | **Education** | **Income** | **Neuroticism** | **Sex** | **Smoking Status** |
|---|---|---|---|---|---|---|---|
| Response to Novel cue |  |  |  |  |  |  | ✔ |
| Threat vs. Novel slope | ✔ |  |  | ✔ |  |  | ✔ |
| Response to Safe cue (after Novel cue) |  |  |  |  |  |  |  |
| Threat vs. Safe slope | ✔ |  |  |  |  |  | ✔ |

*Note: Sex and smoking status were always included in the cortisol models; in all other cases, variables were included if p < 0.2 in the initial screening.*

### Descriptives of study variables

**Supplementary Table 4.** Table of descriptives for predictors and mental health outcomes of interest (*M* Mean, *SD* Standard Deviation, Min, Max, ɑ Cronbach’s Alpha).

| **Variable** | **M** | **SD** | **Min** | **Max** | **α** |
|---|---|---|---|---|---|
| **STRESS EXPOSURE** |  |  |  |  |  |
| Childhood Trauma | 35.77 | 10.73 | 25.00 | 84.00 | 0.89 |
| Threatening Experiences <16y | 5.04 | 7.02 | 0.00 | 50.00 | — |
| Threatening Experiences | 2.86 | 5.73 | 0.00 | 31.00 | — |
| Daily Hassles | 36.20 | 25.41 | 0.00 | 192.00 | 0.95 |
| Perceived Stress | 13.00 | 5.77 | 0.00 | 33.00 | 0.86 |
| Helplessness | 8.10 | 4.13 | 0.00 | 23.00 | 0.83 |
| **STRESS REACTIVITY** |  |  |  |  |  |
| Baseline Cortisol | 3.58 | 3.22 | 0.04 | 43.90 | — |
| Cortisol Increase | 0.10 | 0.97 | −2.38 | 3.59 | — |
| Total Cortisol Volume | 74.24 | 39.21 | −32.85 | 222.63 | — |
| **STRESS REGULATION** |  |  |  |  |  |
| Mindfulness | 82.90 | 9.76 | 50.00 | 117.00 | 0.82 |
| Positive Reappraisal | 13.57 | 3.50 | 4.00 | 20.00 | 0.82 |
| Catastrophizing | 6.00 | 2.27 | 4.00 | 19.00 | 0.71 |
| **PSYCHOLOGICAL DISTRESS** |  |  |  |  |  |
| Anxiety Sensitivity | 11.42 | 6.97 | 0.00 | 40.00 | 0.83 |
| Depression | 4.53 | 3.08 | 0.00 | 19.00 | 0.66 |
| Occupational Exhaustion | 1.97 | 1.21 | 0.00 | 5.80 | 0.87 |

## Supplementary results

### Main effects of the fear task

#### Statistical analysis

Startle responses were analyzed using linear mixed-effects models (LMM; mixed function from the afex package; version 1.3-1; Singmann et al., 2024) with random intercept for subjects. Post-hoc analyses were conducted using the emmeans package (version 1.10.5; Lenth, 2024) with Bonferroni correction for multiple comparisons. To evaluate fear acquisition, responses were modeled with the fixed factors Cue (threat, safe) and Trial (1–12) (10.39% of observations missing). Trial was zero-and mean-centered prior to analysis. Significant interactions were followed by post-hoc trend analyses to compare the estimated slopes of startle responses between the threat and safe cues. To investigate initial startle responses when the novel cue was introduced, an LMM was applied to the first trial of the novelty phase with the fixed factor Cue (threat, safe, novel) (8.19% of observations missing). A significant main effect was followed by pairwise comparisons. To investigate updating of threat expectations when participants learned that the novel and safe cues are both safe (not followed by shock), we modeled startle responses across the Novelty phase using an LMM with fixed factors of Cue (threat, safe, novel) and Trial (1-6) (9.10% of observations missing).

#### Fear Acquisition

Results revealed main effects of Cue (*F*(1, 12427) = 855.80, *p* < .001) and Trial (*F*(1, 12427) = 2325.92, *p* < .001). Importantly, we observed a significant Cue × Trial interaction (*F*(1,12427) = 153.27, *p* < .001). Post-hoc trend analysis confirmed that the rate of change differed significantly between cues (*z* = 12.38, *p* < .001). Specifically, while startle responses to both cues decreased over time, the rate of decline was significantly more pronounced for the safe (β = −1.43) compared to the threat cue (β = −0.85), confirming successful fear acquisition (see **Figure 2A-B**).

#### Responding to novelty

For the first trial of the Novelty phase, results showed that startle responses differed between the cues (main effect of Cue: *F*(1, 12427) = 45.15, *p* < .001). Specifically, startle response to the novel cue were significantly larger than responses to both the threat (β = 3.63, *t*(1081) = 6.96, *p* < .001) and the safe cue (β = 4.70, *t*(1073) = 9.08, *p* < .001; see **Figure 2C**). Notably, the previously established discrimination between threat and safe cue was no longer significant upon introduction of the novel cue (*p* = .119). These findings suggest that the introduction of uncertainty triggered a fear response to the novel cue, which generalized to the safe cue.

Changes in cue-dependent startle responses in the Novelty phase revealed main effects of Cue (*F*(2, 8949.4) = 230.78, *p* < .001) and Trial (*F*(1, 8964.7) = 568.39, *p* < .001), as well as a significant Cue × Trial interaction (*F*(1, 8963.6) = 51.73, *p* < .001). Post-hoc trend analysis confirmed that the rate of change differed significantly between cues. As expected, compared to the threat cue (β = −0.53), startle responses to the safe cue (β = −1.16) decreased more strongly (*z* = 5.44, *p* < .001), to a level similarly to what it had been before the novel cue had been introduced (EMM_Acq trial 12_ = 42.0, EMM_Nov trial 6_ = 41.7). As participants learned that also the novel cue (β = −1.71) was safe, responses drop significantly compared to the threat cue (*z* = 10.17, *p* < .001). Consistent with a higher first trial response, the rate of decline was stronger for the novel compared to the safe cue (*z* = 4.71, *p* < .001).

### Associations with fear acquisition strength or efficiency

Besides the association of fear acquisition strength and occupational exhaustion as outlined in the main manuscript, none of our predictors of interest predicted individual differences in fear acquisition strength or efficiency after exclusion of non-learners (all *p* ≥ .137). Life adversity experienced within the past year (LTE-Q), however, predicted reduced fear acquisition strength when non-learners were included (β = −0.10, 95% CI = [-0.17,-0.02], *p* = .014, 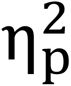 = .01; overall model: *F*(4, 631) = 5.70, *p* < .001, Adj. *R*² = .029). Individual differences in fear acquisition strength or efficiency also did not significantly predict self-reported measures of anxiety sensitivity and depressive symptomatology, neither before exclusion of non-learners (all *p* ≥ .420), nor thereafter (all *p* ≥ .105).

**Supplementary Figure 3.**
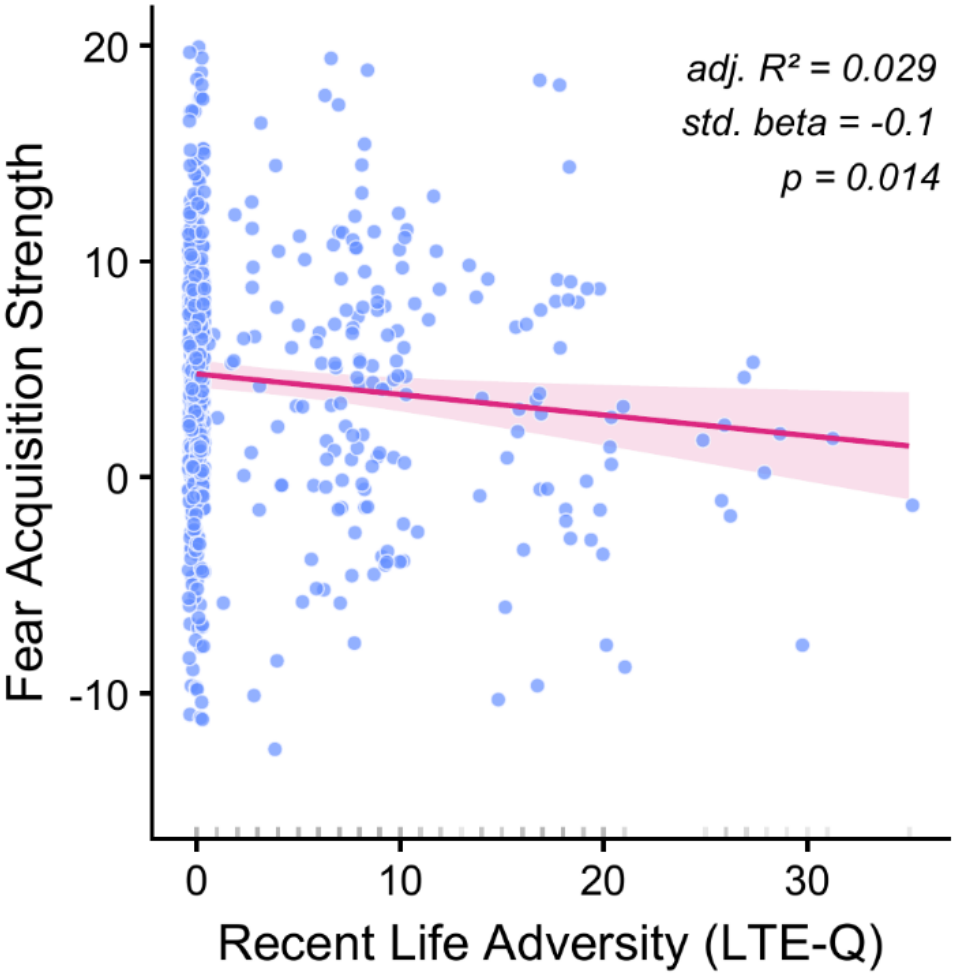
Adverse life events experienced within the past year predicted reduced fear acquisition strength. Blue dots represent individual participants (jittered); the pink line and ribbon indicate the regression fit and 95% confidence interval. Fear system flexibility is expressed as a residualized differential slope centered at 0.

### Early-life adversity and catastrophizing tendency predict reduced efficiency to re-learn threat-safety discrimination

Early-life adversity (LTE-Q) showed a marginal positive association with the safe compared to the threat slope (β = 0.09, 95% CI = [-0.005,0.19], *p* = .062, 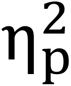 = .01; overall model: *F*(3, 416) = 2.83, *p* = .038, Adj. *R*² = .013), suggesting that individuals who experienced a higher number of impactful adverse early-life events might show a tendency to be more efficient in re-learning to differentiate known safety from threat (**Supplementary Figure 3A**). Removing the most extreme case (LTE-Q score of) did not change the results (*p* = .065). Catastrophizing tendency showed a significant negative association with the safe compared to the threat slope (β = −0.14, 95% CI=[-0.24,-0.05], *p* = .004, 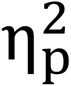 = .02), suggesting that individuals with a stronger tendency toward catastrophizing showed a reduced ability to re-learn to differentiate known safety from threat (**Supplementary Figure 3B**).

**Supplementary Figure 4.**
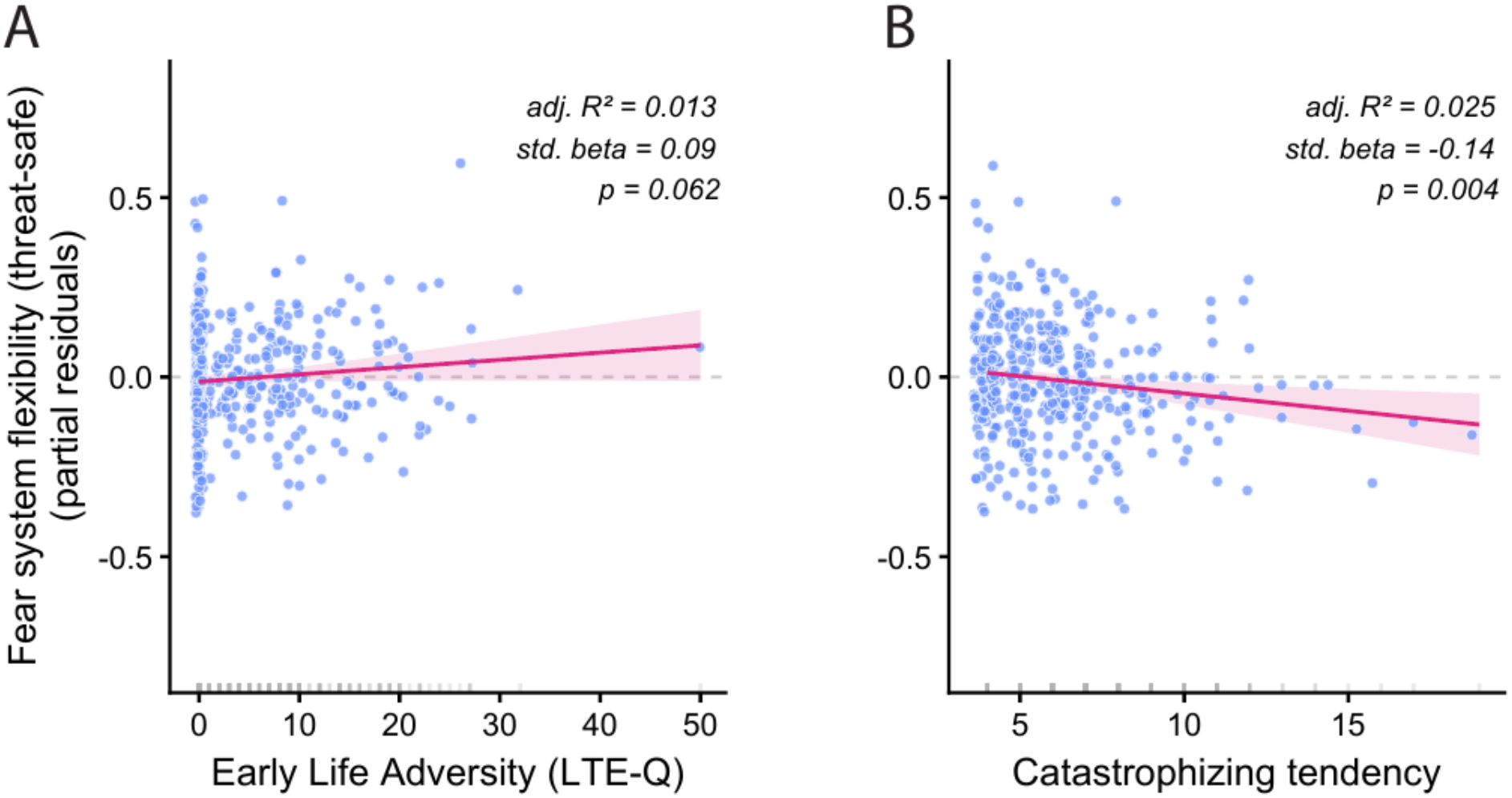
Impact of early-life adversity and catastrophizing tendency on threat vs. safe cue discrimination. (A) A stronger perceived impact of adverse events experienced during childhood and early adolescence (< age 16) marginally predicted enhanced fear system flexibility. (B) A stronger tendency toward catastrophizing was associated with reduced fear system flexibility. Scatterplot displays partial residuals adjusted for covariates. Blue dots represent individual participants (jittered); the pink line and ribbon indicate the regression fit and 95% confidence interval. Fear system flexibility is expressed as a residualized differential slope centered at 0.

### Individual differences in efficiency to re-learn threat-safety discrimination predict occupational exhaustion

Occupational exhaustion was significantly predicted by individual differences in the ability to re-learn to differentiate known safety from threat (β = −0.10, 95% CI = [-1.50,-0.01], *p* = .028, 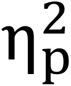 = .01; overall model: *F*(5, 380) = 18.43, *p* < .001, Adj. *R*²= .185; **Supplementary Figure 4**). This suggests that beyond the observed difficulty to update expectations to the novel cue, a difficulty to re-learn to differentiate known safety from threat is associated with a higher likelihood to experience increased occupational exhaustion.

**Supplementary Figure 5.**
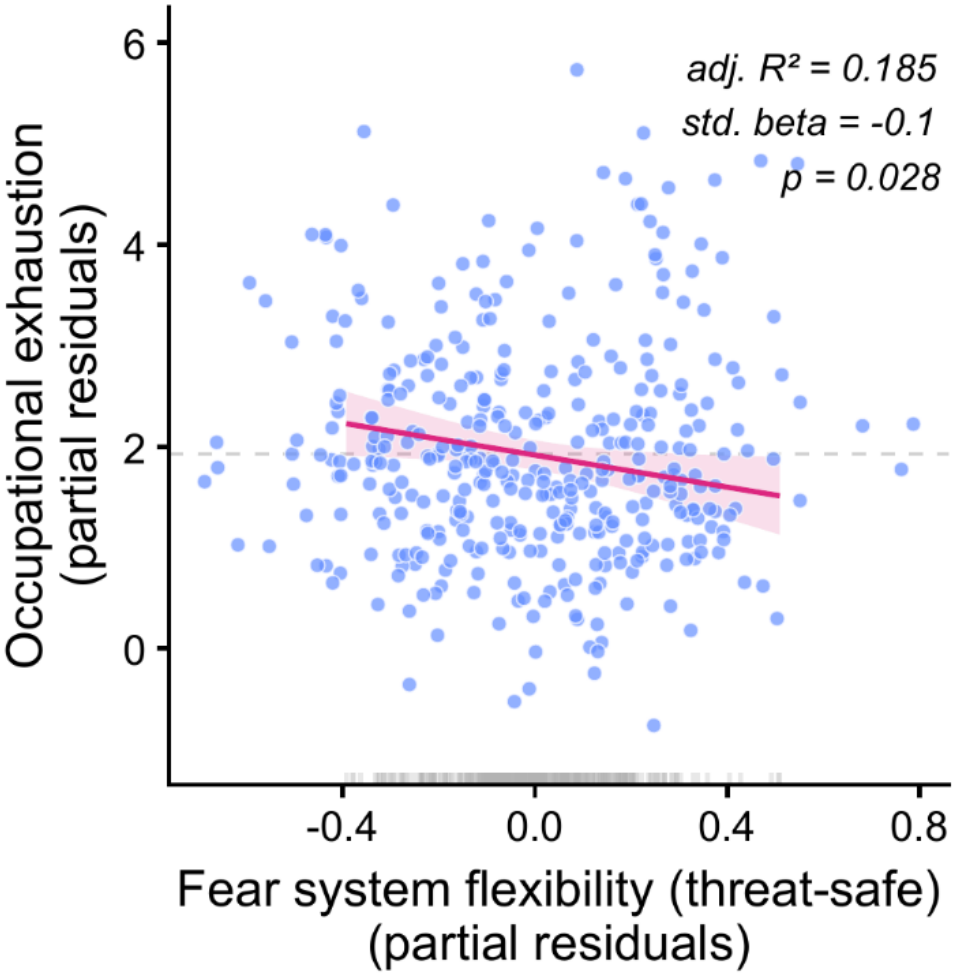
Reduced threat vs. safe cue discrimination predicts occupational exhaustion. A reduced ability to re-learn to differentiate known safety from threat significantly predicted an increase in burnout-related levels of occupational exhaustion. Scatterplot displays partial residuals adjusted for covariates. Blue dots represent individual participants (jittered); the pink line and ribbon indicate the regression fit and 95% confidence interval. Fear system flexibility is expressed as a residualized differential slope centered at 0.

### Correlation matrix of predictors and mental health outcomes of interest

**Supplementary Figure 6.**
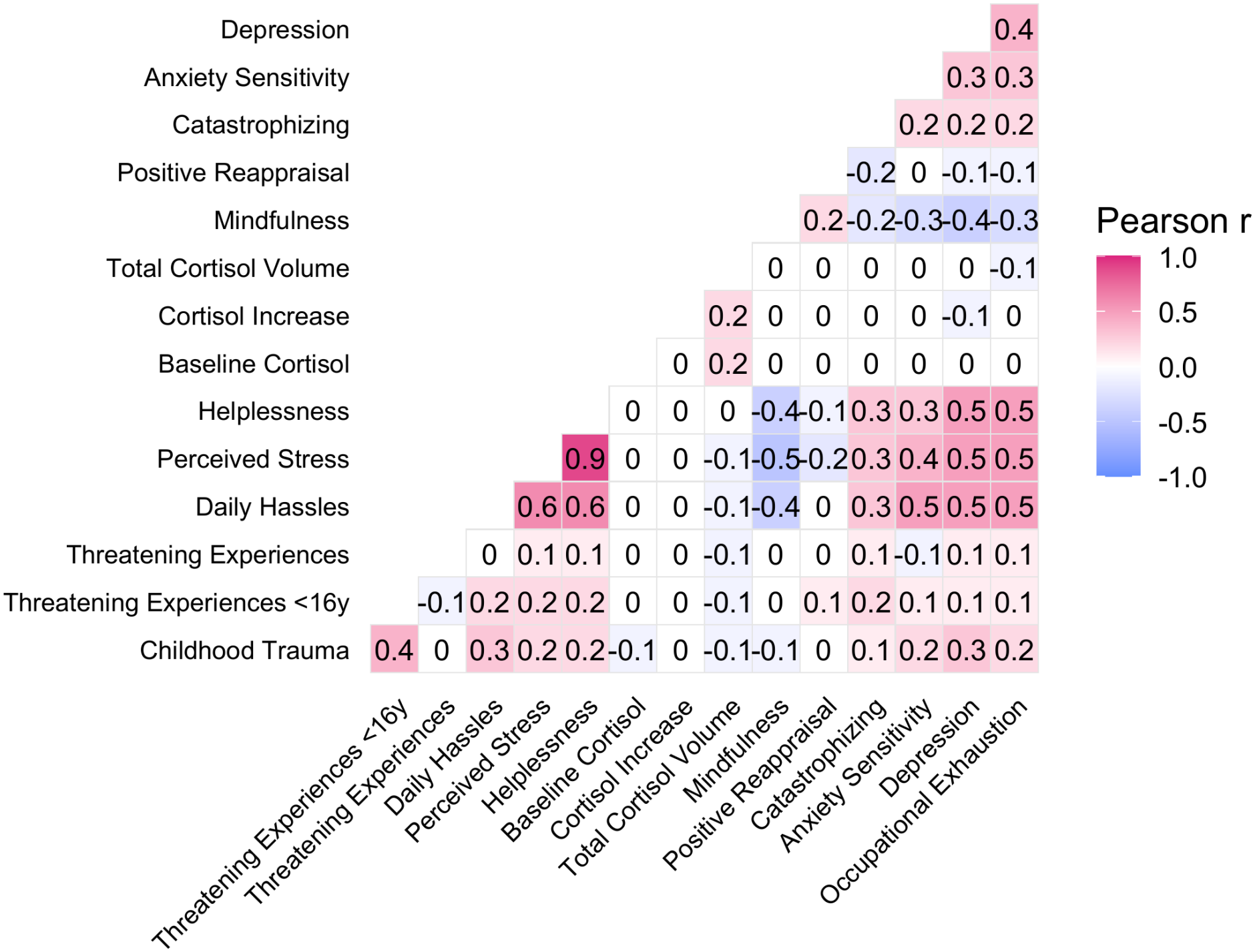
Zero-order correlations (Pearson’s correlation coefficients) between predictors and mental health outcomes of interest. Daily Hassles, Perceived Stress (PSS), and Helplessness (PSS-helplessness) were assessed for the past month, Threatening Experiences (*LTE-Q*) were assessed for the past year, indicating recent life adversity, in contrast to Childhood Trauma and Threatening Experiences before the age of 16 years.

